# Apolipoprotein M in severe acute kidney injury and a murine model of cisplatin-induced kidney injury

**DOI:** 10.64898/2026.12.07.771651

**Authors:** Hidehiko Nakano, Teruhiko Yoshida, Ikumi Onohara, Tomo Shimizu, Kent Doi, Yutaka Yatomi, Makoto Kurano

## Abstract

**Introduction:** The clinical relevance of circulating apolipoprotein M (ApoM) and its biological role in acute kidney injury (AKI) have not been fully elucidated so far, although previous studies reported protective effects of ApoM on chronic kidney disease and sepsis.

**Methods:** Serum ApoM levels were measured in critically ill patients with AKI requiring dialysis (AKI-D) at dialysis initiation and their associations with mortality and major adverse kidney events at 90 days (MAKE90) were assessed. Cisplatin-induced AKI was examined in wild-type, ApoM-knockout (KO), and ApoM-overexpressing mice. Potential mechanisms were investigated by bulk RNA sequencing (RNA-seq) and experiments in HK-2 cells.

**Results:** Among 70 patients with AKI-D, 11 died and MAKE90 occurred in 25 patients. Serum ApoM levels were lower in patients with AKI-D than in healthy individuals and were significantly lower in patients with MAKE90 than in those without MAKE90. Lower serum ApoM levels remained independently associated with MAKE90 after multivariable adjustment. Meanwhile, circulating ApoM was not reduced in cisplatin-induced AKI in mice, suggesting that kidney injury itself may not fully account for the reduction in circulating ApoM. Systemic ApoM deficiency exacerbated renal dysfunction and tubular injury after cisplatin treatment. Baseline renal RNA-seq revealed decreased expression of *Serpina3k* and *Zbtb16* in ApoM-KO mice, and their knockdown experiments in HK-2 cells demonstrated reduced cell viability under cisplatin-treated conditions. Systemic ApoM overexpression did not provide additional protection against cisplatin-induced AKI.

**Conclusions:** ApoM may have a homeostatic role in kidney protection, and circulating ApoM may serve as a potential prognostic biomarker in patients with AKI-D.

**Plain Language Summary:** Acute kidney injury (AKI) commonly occurs in critically ill patients and can lead to poor outcomes. Although several biomarkers of AKI have been identified, few are closely linked to the underlying mechanisms or patient outcomes. Therefore, identifying mechanisms associated with kidney vulnerability and adverse outcomes remains important. Apolipoprotein M (ApoM) circulates primarily as a component of high-density lipoprotein (HDL) and carries a signaling molecule called sphingosine-1-phosphate (S1P). ApoM-bound S1P regulates vascular function, inflammation, and cell survival.

We evaluated blood ApoM levels in 70 critically ill patients with severe AKI requiring dialysis and examined whether these levels were associated with outcomes 90 days later. We also studied mice and kidney cells to investigate whether ApoM affects susceptibility to kidney injury.

Lower ApoM levels were independently associated with poorer kidney-related outcomes. In mice, cisplatin-induced kidney injury alone did not decrease circulating ApoM. Loss of ApoM made cisplatin-induced kidney injury more severe and was associated with changes in proteins and metabolites involved in mitochondrial function. Under baseline conditions without cisplatin treatment, ApoM-deficient mice also showed reduced expression of genes that may contribute to cellular homeostasis and responses to injury. However, increasing ApoM above normal levels did not provide additional protection.

These findings suggest that ApoM may help maintain the kidney’s natural ability to withstand injury. Blood ApoM levels may also have potential as a marker for predicting outcomes in patients with severe AKI.

## Introduction

Acute kidney injury (AKI) is a common complication in hospitalized and critically ill patients and is associated with increased morbidity and mortality.[1,2] AKI occurs in approximately one in five hospitalized adults,[3] and more than half of patients admitted to intensive care units.[4] Mortality reaches 44–50% among patients with AKI requiring renal replacement therapy (dialysis-requiring AKI; AKI-D).[5,6] Current management of AKI is largely supportive, and no specific pharmacological therapy has been established.[7] Although numerous biomarkers[8] and risk prediction models[9] have been proposed, few are closely linked to the underlying mechanisms or clinical outcomes of AKI. Therefore, identifying mechanisms associated with kidney vulnerability and adverse outcomes remains important.

Apolipoprotein M (ApoM) is produced mainly in the liver and the kidney, particularly in proximal tubular epithelial cells.[10] ApoM circulates primarily as a component of high-density lipoprotein (HDL)[11] and serves as a major carrier of sphingosine-1-phosphate (S1P) on HDL. ApoM-bound S1P regulates vascular barrier integrity, inflammatory responses, and cell survival signaling through S1P receptors.[12,13]

Previous studies have suggested that the ApoM/S1P axis exerts protective effects in kidney disease. In mouse models of chronic kidney disease (CKD) including IgA nephropathy[14] and diabetic nephropathy,[15] ApoM deficiency was associated with aggravated disease phenotypes. Similar findings were observed in a sepsis mouse model. ApoM knockout (KO) aggravated mortality and organ injury including AKI, whereas systemic ApoM overexpression exerted protective effects.[16] In contrast, a recent study demonstrated that kidney-specific ApoM overexpression did not confer protection in cisplatin-induced or ischemia–reperfusion AKI models.[17] These findings suggest that ApoM-related effects on AKI have not been fully elucidated, especially in clinical settings.

In humans, plasma ApoM concentrations have been reported to decrease markedly in patients with sepsis and systemic inflammatory response syndrome, with the degree of reduction reflecting disease severity.[18] However, the significance of circulating ApoM in severe AKI and its association with clinical outcomes remain unclear.

We retrospectively evaluated blood ApoM levels and their associations with clinical outcomes in critically ill patients with AKI-D. By using genetically engineered animals, we evaluated the impact of ApoM on cisplatin-induced kidney injury and explored its biological role through kidney transcriptomic and proximal tubular cell analyses.

## Materials and Methods

### Human subjects

This study was conducted as a retrospective analysis using stored samples from a previously established AKI-D cohort at the University of Tokyo Hospital from August 2016 to March 2018.[19] Patients younger than 18 years, those who underwent continuous renal replacement therapy (CRRT) for <12 hours, and those who voluntarily discontinued intensive care were excluded.

Serum ApoM levels were measured in samples collected at the time of CRRT initiation. Study outcomes were 90-day mortality and major adverse kidney events at 90 days (MAKE90), defined as a composite of renal non-recovery (an eGFR decline of more than 25% from baseline, renal replacement therapy dependence), or death within 90 days after CRRT initiation. Multivariable logistic regression analysis was performed to assess the independent association between serum ApoM levels and MAKE90, while multinomial logistic regression separately evaluated renal non-recovery and mortality; both models were adjusted for age, sex, and baseline serum creatinine. Renal recovery was used as the reference category in the multinomial logistic regression model. Serum ApoM levels in critically ill patients were classified using quartile cutoffs derived from the distribution of serum ApoM levels in 225 healthy subjects, as reported previously.[20] The cutoff values were as follows: Q1, <15.85 µg/mL; Q2, 15.85–19.81 µg/mL; Q3, 19.82–27.74 µg/mL; Q4, ≥27.75 µg/mL.

This study was conducted in accordance with the ethical principles of the Declaration of Helsinki and was approved by the Institutional Research Ethics Committee of the University of Tokyo (approval numbers 2602-(11), 2810-(13), and 11239-(2)). Reporting of the clinical observational component followed the Strengthening the Reporting of Observational Studies in Epidemiology (STROBE) statement, where applicable. The completed STROBE checklist is provided in the **Supplementary Methods**.

### Measurement of ApoM

The human ApoM (hApoM) levels were measured using an enzyme-linked immunosorbent assay method developed and validated by us as previously described.[20]

### Animal experiments

To evaluate circulating ApoM levels in cisplatin-induced nephropathy, 12–20-week-old wild-type (WT) 129SvJ mice were employed. This ancillary investigation was conducted in conjugation with another animal experiment to minimize animal use in accordance with the 3Rs principles. Cisplatin (Nippon Kayaku Co., Ltd., Tokyo, Japan) or vehicle was administered intraperitoneally as a single 15 mg/kg or 30 mg/kg dose, and blood was collected 3 days after injection.

For experiments using ApoM-KO mice, 10–12-week-old male C57BL/6 ApoM-KO mice generated using the CRISPR-Cas9 system were used, as previously reported.[16] We administered a single intraperitoneal injection of 15 mg/kg or 30 mg/kg body weight of cisplatin (Nippon Kayaku, Tokyo, Japan). Mice were euthanized 4 days after cisplatin was injected, and the kidneys and blood were collected for analysis.

For ApoM overexpression experiments, 10–12-week-old male C57BL/6 mice, purchased from CLEA Japan (Tokyo, Japan), were injected via the tail vein with adenoviral vectors encoding hApoM or green fluorescent protein (GFP), as previously reported,[21] at a dose of 1.0 × 10^7^ PFU/g body weight. Cisplatin (30 mg/kg body weight) was administered 4 days after adenoviral vector injection, and plasma and kidney samples were collected 4 days after cisplatin injection. To assess the involvement of S1PR1/3 signaling in the effect of ApoM overexpression, the S1PR1/3 antagonist VPC23019 (Cayman Chemical, MI, USA) was administered intraperitoneally at 0.75 mg/kg per dose twice daily from the day before cisplatin administration until 1 hour before sample collection.

The primary renal function outcome was serum creatinine, and additional kidney injury outcomes included blood urea nitrogen and histological quantification of proximal tubular injury.

We performed each animal experiment simultaneously to minimize potential effects of different cisplatin lots and individual variability among mice. All animal experiments were approved by the Animal Committee of the University of Tokyo (P11-074, P16-044, A25M0667) and conducted in accordance with institutional animal care guidelines. Mice were maintained under specific pathogen-free conditions with ad libitum access to standard chow and water under a 12-hour light/dark cycle, monitored daily for signs of distress, and anesthetized with pentobarbital before blood and tissue collection. Animal experiments are reported in accordance with the ARRIVE 2.0 guidelines, where applicable. The completed ARRIVE author checklist is provided in the **Supplementary Methods.**

### Cell experiments

HK-2 and HepG2 cells (human proximal tubular epithelial cell line and human hepatocellular carcinoma cell line, respectively) were obtained from the American Type Culture Collection (VA, USA). HK-2 cells were cultured in Dulbecco’s modified Eagle’s medium (DMEM)/F12 (048-29785; Wako, Osaka, Japan), and HepG2 cells were cultured in DMEM (044-29765; Wako, Osaka, Japan). Both media were supplemented with 10% fetal bovine serum (554-02655, BioSera, CA, USA) and 1% penicillin/streptomycin (168-23191; Wako, Osaka, Japan).

For knockdown experiments, HK-2 cells were transfected with siRNAs targeting APOM, ZBTB16, SERPINA4, or SERPINA3K, or with a control siRNA (Sigma-Aldrich, MO, USA). Adenoviral vectors were used for the overexpression of ApoM or GFP as a control in HK-2 and HepG2 cells, as previously reported.[22] Twenty-four hours after seeding, the cells were infected with adenoviral vectors at a multiplicity of infection of 25 and incubated for 48 hours before use in the experiments. The concentrated conditioned medium was collected from HepG2 cells overexpressing ApoM or GFP.

### Histological analysis

For histological analysis, the kidneys were resected from the mice after perfusion with phosphate-buffered saline. Formalin-fixed sections were stained with periodic acid-Schiff. Proximal tubule injury was determined with the following findings: brush border loss, epithelial flattening/simplification, tubular dilation, epithelial cell sloughing, cytoplasmic vacuolization, focal necrosis, and intratubular cast formation.[23] To evaluate proximal tubular injury, we measured the area of cortical proximal tubules using ImageJ2 software (ver2.16.0/1.54p from the National Institutes of Health) and calculated the percentage of the injured proximal tubules. Five fields per kidney were analyzed, and the mean value was used for the analysis. To assess DNA fragmentation associated with cell death, terminal deoxynucleotidyl transferase-mediated dUTP nick-end labeling (TUNEL) staining was performed using a commercially available TUNEL assay kit (ab206386, Abcam, Cambridge, UK) according to the manufacturer’s instructions.

### Western blotting

Western blotting was performed using 10–20 µg of kidney or cellular proteins or a volume corresponding to 0.5 µL of plasma. Kidney and cellular proteins were extracted using the RIPA lysis buffer (Santa Cruz Biotechnology). The anti-human APOM serum antibody was developed as previously described [21]. **Supplementary Table 1** shows the other antibodies used in this study.

### Metabolome analyses

Metabolome analyses were performed with a gas chromatography–mass spectrometry system (QP2020; Shimadzu Corporation, Kyoto, Japan) as previously described [24]. The measured values were normalized to protein levels. Among metabolites related to glycolysis, the tricarboxylic acid (TCA) cycle, and amino acids involved in anaplerotic pathways, those that were reliably detectable were measured.

### Bulk RNA sequencing and quantitative reverse-transcription polymerase chain reaction

To evaluate the effect of genetic deletion of ApoM on transcriptome, bulk RNA sequencing (RNA-seq) of kidney tissue was performed under baseline conditions without AKI using three biological replicates per genotype. Total RNA was extracted using the GenElute™ Mammalian Total RNA Miniprep Kit (RTN350, Sigma-Aldrich, MO, USA), and total RNA quantity and quality were assessed using a NanoDrop spectrophotometer (Thermo Fisher Scientific, Waltham, MA, USA) and TapeStation RNA ScreenTape (Agilent Technologies, Santa Clara, CA, USA).

Library preparation, sequencing, primary data processing, and differential gene expression analysis were performed by GENEWIZ, Azenta Japan Corp. (Tokyo, Japan), as described in the **Supplementary Methods**. Transcription factor activity was inferred using the CollecTRI regulon resource [25] implemented in decoupleR [26], with activity scores estimated using the univariate linear model method.

Selected genes identified in exploratory renal RNA-seq were further validated by reverse-transcription quantitative polymerase chain reaction (RT-qPCR) using kidney tissue from independent biological samples (n = 6 per genotype). To examine whether these transcriptional changes were also observed outside the kidney, the same genes were evaluated in liver tissue obtained from the same animals. For RT-qPCR, total RNA was extracted and quality-assessed as described above, reverse-transcribed into cDNA, and subjected to quantitative PCR using gene-specific primers on an Applied Biosystems 7300 Real-Time PCR System (Thermo Fisher Scientific, Waltham, MA, USA).

### Statistical analysis

Statistical analyses were performed using R software (version 4.2.3; R Foundation for Statistical Computing, Vienna, Austria). Clinical continuous variables are expressed as the median [interquartile range], and categorical variables are expressed as frequencies (%). Experimental data are presented as the mean ± standard deviation, unless otherwise indicated. Differences between the two groups were evaluated using Student’s t-test for normally distributed data and the Mann–Whitney U test for non-normally distributed data. Differences among three or more groups were assessed using one-way analysis of variance, followed by the Tukey–Kramer test for post hoc comparisons, or the Kruskal–Wallis test as appropriate. The threshold for statistical significance was set at p < 0.05. For transcriptomic and metabolomic analyses, p-values were adjusted for multiple testing using the Benjamini–Hochberg method.

## Results

### Lower serum ApoM levels were associated with MAKE90 in patients with AKI-D

Of 109 patients who received CRRT for AKI, 70 with available 90-day outcome data were included. Their median age was 63.5 [50.2–75.8] years, 75.7% were male, and the median CRRT duration was 3.0 [2.0–6.8] days (**Supplementary Table 2**). Among the 70 patients, 11 died and MAKE90 occurred in 25 patients. Serum ApoM levels were lower in patients with AKI requiring dialysis (AKI-D) than in healthy individuals in analyses stratified by 90-day survival (**Figure 1A**) and MAKE90 status **(Figure 1B**). Among AKI-D patients, ApoM levels were not associated with 90-day survival (**Supplementary Table 2**), but were significantly lower in those with MAKE90 than those without MAKE90 (8.5 [6.0–13.0] vs. 11.0 [9.3–15.6] µg/mL, p = 0.024; **Supplementary Table 3**). In multivariable logistic regression analyses, lower serum ApoM levels remained independently associated with MAKE90 after adjustment for age, sex, and baseline serum creatinine (adjusted OR 0.86; 95% CI, 0.75–0.97; p = 0.017). Multinomial logistic regression further demonstrated a significant association with renal non-recovery, but not mortality (**Table 1**). Based on quartiles defined in healthy subjects [20], 60 patients were in Q1 (<15.85 µg/mL), 6 in Q2 (15.85–19.81 µg/mL), and 4 in Q3 (19.82–27.74 µg/mL), with no patients in Q4 (≥27.75 µg/mL). Of the 11 patients who died, 10 were classified in Q1 and 1 was in Q2. Of the 25 patients with MAKE90, 24 were in Q1 and 1 was in Q2 (**Figure 1C, Supplementary Table 4**). Because ApoM levels were decreased in critically ill patients with severe kidney injury and were associated with poor outcomes, we next sought to distinguish whether reduced ApoM was a consequence of kidney injury itself or reflected the systemic pathophysiology of critical illness. We therefore examined circulating ApoM in a cisplatin-induced murine AKI model, which induces direct kidney injury without recapitulating the systemic pathophysiology characteristic of critical illness.

**Figure 1.**
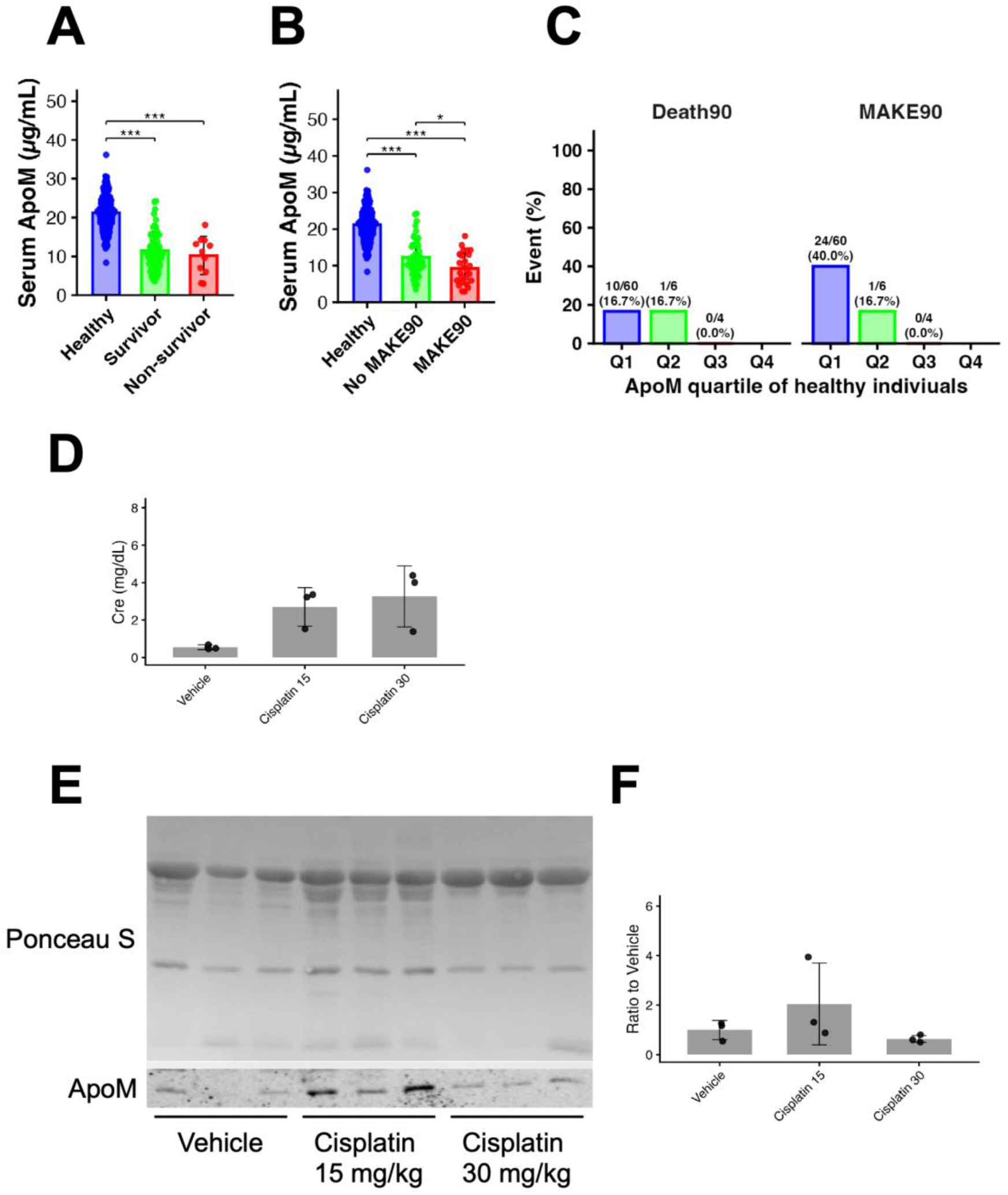
Serum ApoM levels in patients with acute kidney injury requiring dialysis (AKI-D) and in a mouse model of cisplatin-induced AKI. Serum ApoM levels in healthy individuals (n = 225) and patients with AKI-D stratified by (A) 90-day survival status: survivors (n = 59) and nonsurvivors (n = 11), and (B) MAKE90 status: patients without MAKE90 (n = 45) and those with MAKE90 (n = 25). (C) Serum ApoM quartiles and 90-day outcomes. (D) Serum creatinine levels in cisplatin- and vehicle-treated mice. (E, F) Serum ApoM levels in cisplatin- and vehicle-treated mice.

**Table 1.** Results of multivariable and multinomial logistic regression analyses.

| **Multivariable logistic regression: MAKE90** | **Adjusted OR (95% CI)** | **p** |
|---|---|---|
| **Serum ApoM, µg/mL** | 0.86 (0.75–0.97) | 0.017 |
| **Age, years** | 1.00 (0.97–1.03) | 0.983 |
| **Male** | 0.99 (0.30–3.49) | 0.990 |
| **Cr baseline, mg/dL** | 1.11 (0.60–1.97) | 0.722 |
| **Multinomial Logistic Regression: Renal non-recovery** | **Adjusted RRR (95% CI)** | **p** |
| **Serum ApoM, µg/mL** | 0.80 (0.66–0.96) | 0.015 |
| **Age, years** | 0.99 (0.94–1.03) | 0.525 |
| **Male** | 1.36 (0.63–2.92) | 0.434 |
| **Cr baseline, mg/dL** | 1.45 (0.77–2.74) | 0.249 |
| **Multinomial Logistic Regression: Death** |  |  |
| **Serum ApoM, µg/mL** | 0.91 (0.78–1.07) | 0.260 |
| **Age, years** | 1.03 (0.98–1.08) | 0.256 |
| **Male** | 0.78 (0.32–1.91) | 0.591 |
| **Cr baseline, mg/dL** | 0.53 (0.16–1.80) | 0.312 |

MAKE90, major adverse kidney events at day 90; OR, odds ratio; CI, confidence interval; RRR, relative risk ratio; ApoM, apolipoprotein M; Cr, creatinine

### Serum ApoM levels were not significantly altered in cisplatin-induced nephropathy

We investigated whether blood ApoM levels were altered in mice challenged with cisplatin. Serum creatinine levels were elevated in cisplatin-treated mice (**Figure 1D**). ApoM levels did not differ significantly between the cisplatin-treated and vehicle-treated groups (**Figure 1E**, **1F**). These results suggest that cisplatin-induced kidney injury was not accompanied by a reduction in serum ApoM levels under the experimental conditions, raising the possibility that systemic pathophysiological changes associated with critical illness may contribute to low ApoM levels in patients with AKI-D. Therefore, we next examined whether reduced ApoM levels modify susceptibility to kidney injury.

### ApoM KO exacerbates cisplatin-induced nephropathy

To investigate the effect of ApoM deficiency on cisplatin-induced kidney injury, we assessed the severity of cisplatin nephropathy in ApoM-KO mice. Cisplatin was administered at 15 or 30 mg/kg to WT and KO mice (Cis 15 or Cis 30). On day 4, two KO mice in the Cis 30 group died, leaving five mice per genotype for comparison in the Cis 30 group (**Figure 2A**).

**Figure 2.**
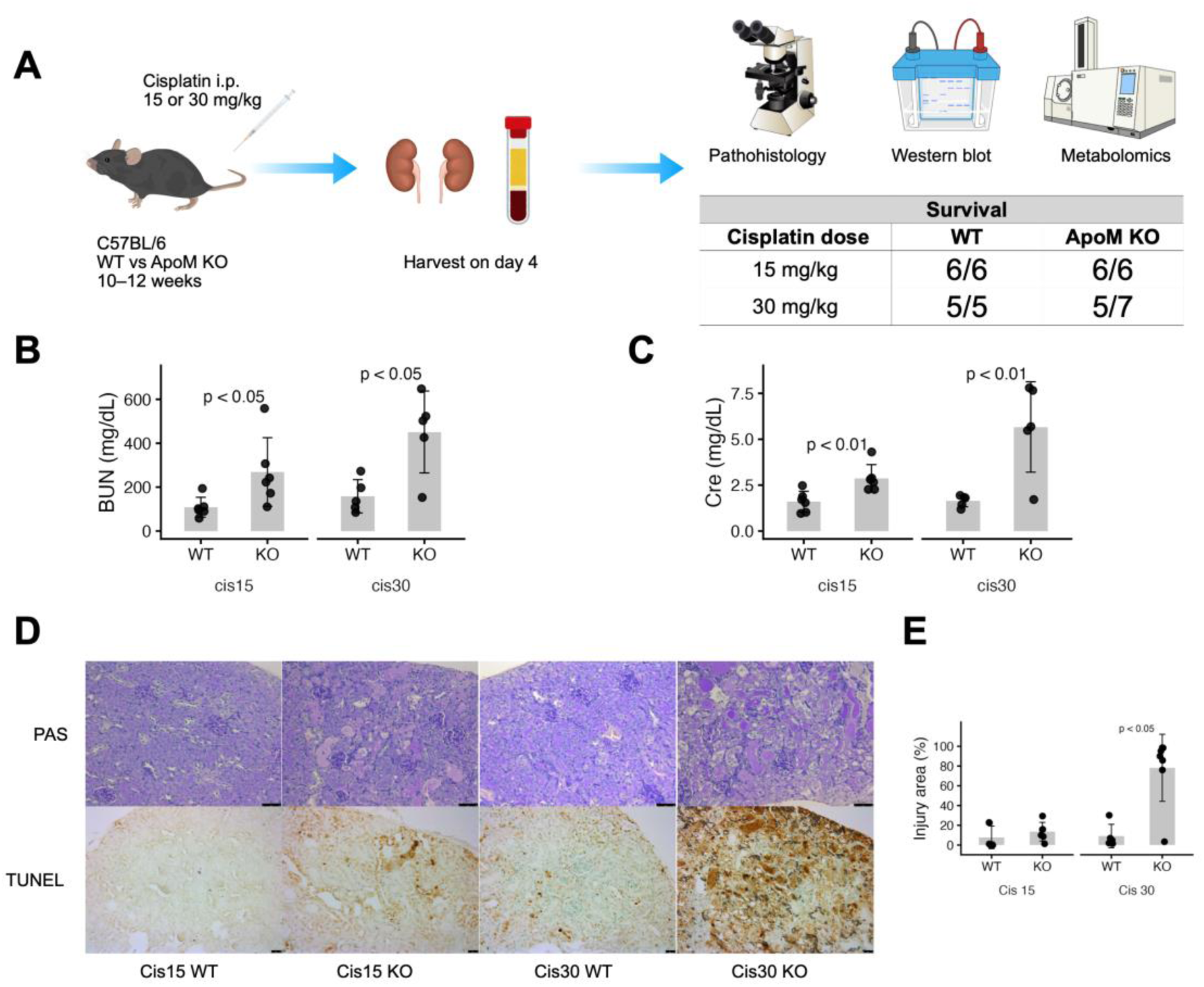
ApoM knockout aggravates cisplatin-induced nephropathy in mice. (A) Experimental scheme. (B, C) Blood urea nitrogen and creatinine levels. (D) Representative images of periodic acid-Schiff (PAS) and terminal deoxynucleotidyl transferase-mediated dUTP nick-end labeling (TUNEL) staining of kidney sections. (E) Percentage of injured proximal tubular area assessed in PAS-stained kidney sections.

In blood samples collected 4 days after cisplatin administration, blood urea nitrogen and serum creatinine levels were elevated in both WT and KO mice, and the increments were significantly greater in KO mice (**Figure 2B**, **2C**). Histological analyses demonstrated that the percentage of the injured proximal tubular area was significantly increased in KO mice in the Cis 30 group (**Figure 2D**, **2E**).

### ApoM KO attenuates Akt activation and alters markers of apoptosis and mitochondrial homeostasis in cisplatin nephropathy

ApoM primarily functions as a carrier of S1P, which regulates cell proliferation and survival in various cell types through pathways including S1PR1-Akt signaling. Therefore, to investigate the mechanisms underlying the aggravated kidney injury observed in ApoM-KO mice after cisplatin treatment, we assessed Akt phosphorylation as a downstream signaling event associated with S1P receptor activation, together with markers related to apoptosis and mitochondrial homeostasis.

Akt phosphorylation in kidney tissue was significantly reduced in KO mice in both Cis 15 (**Supplementary Figure 1A, 1B**) and Cis 30 (**Figure 3A**, **3B**) groups, indicating attenuated Akt activation. Although cleaved caspase-3 levels did not differ significantly between WT and KO mice, the BAX/BCL-2 ratio was increased in KO mice in both the Cis 15 (**Supplementary Figure 1C, 1D**) and Cis 30 (**Figure 3C**, **3D**) groups. TUNEL staining also showed more prominent DNA fragmentation in renal tubular cells of KO mice, particularly in the Cis 30 group (**Figure 2D**). We next investigated SIRT1, PGC-1α, and TFAM expression in kidney tissue as markers associated with mitochondrial regulation and homeostasis. In KO mice, SIRT1 expression tended to be reduced in the Cis 15 group (**Supplementary Figure 1E, 1F**), although the difference was not statistically significant, and was significantly reduced in the Cis 30 group (**Figure 3E**, **3F**). PGC-1α and TFAM expression levels were significantly decreased in both the Cis 15 (**Supplementary Figure 1E, 1F**) and Cis 30 (**Figure 3E**, **3F**) groups.

**Figure 3.**
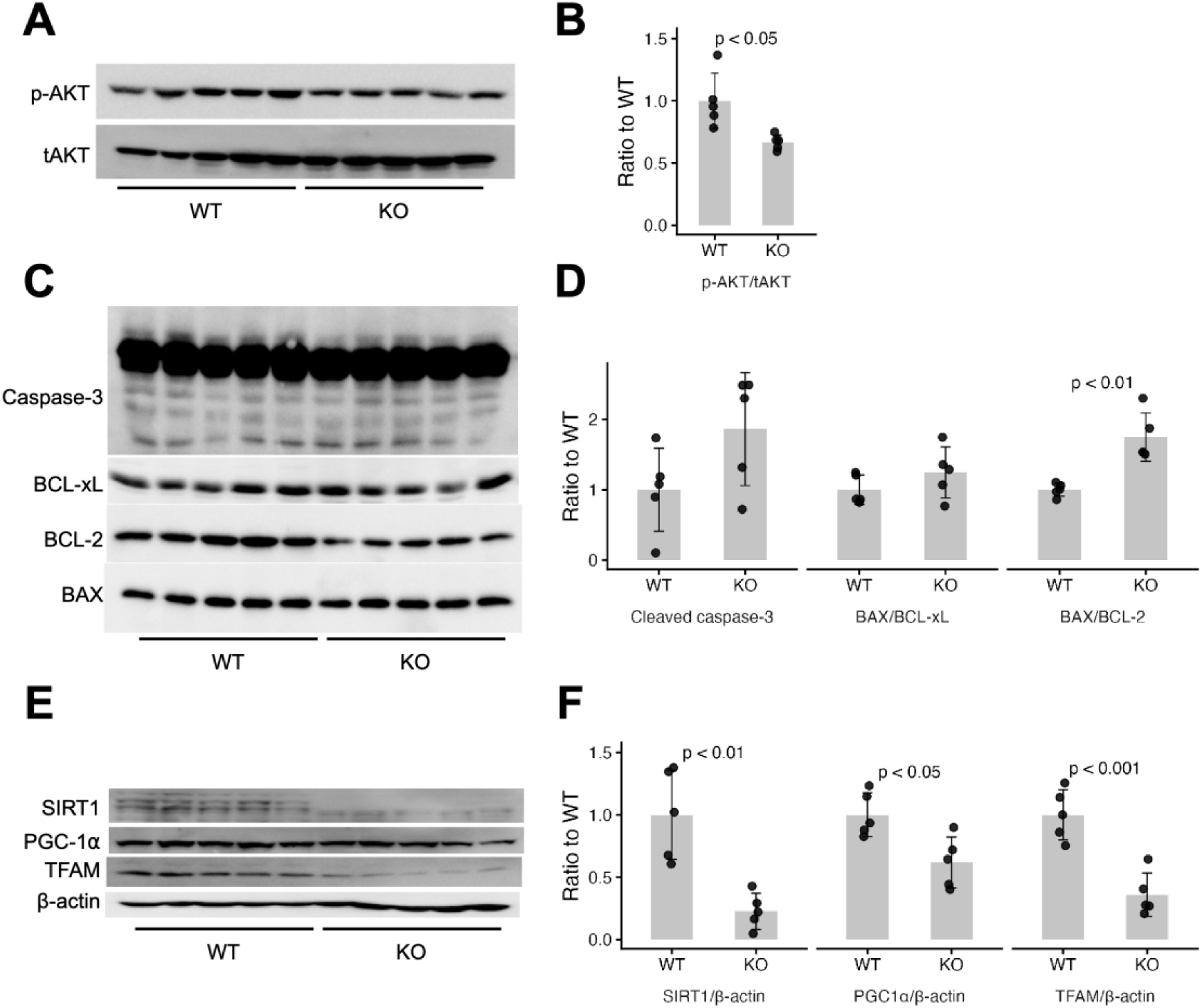
Renal expression of proteins related to Akt signaling, apoptosis, and mitochondrial homeostasis in wild-type and ApoM-knockout mice after cisplatin treatment. (A, C, E) Representative western blot images. (B) Quantification of p-Akt/total Akt. (D) Quantification of cleaved caspase-3, BAX/BCL-xL, and BAX/BCL-2 ratios. (F) Quantification of SIRT1, PGC-1α, and TFAM.

### ApoM KO alters metabolites related to the TCA cycle and anaplerosis in cisplatin nephropathy

A metabolic analysis was performed to further investigate changes associated with mitochondrial dysfunction. Metabolite heatmaps are shown in **Figure 4A** and **Supplementary Figure 2A**. In KO mice in the Cis 30 group, TCA cycle metabolites showed a distinct pattern, with significant reductions in citrate, aconitic acid, and isocitric acid, along with a significant increase in succinate (**Figure 4B**, **4C**). In contrast, no significant differences were observed in the Cis 15 group (**Supplementary Figure 2B, 2C**). No significant differences were observed in glycolytic metabolites in either the Cis 30 group (**Figure 4D**, **4E**) or the Cis 15 group (**Supplementary Figure 2D, 2E**).

**Figure 4.**
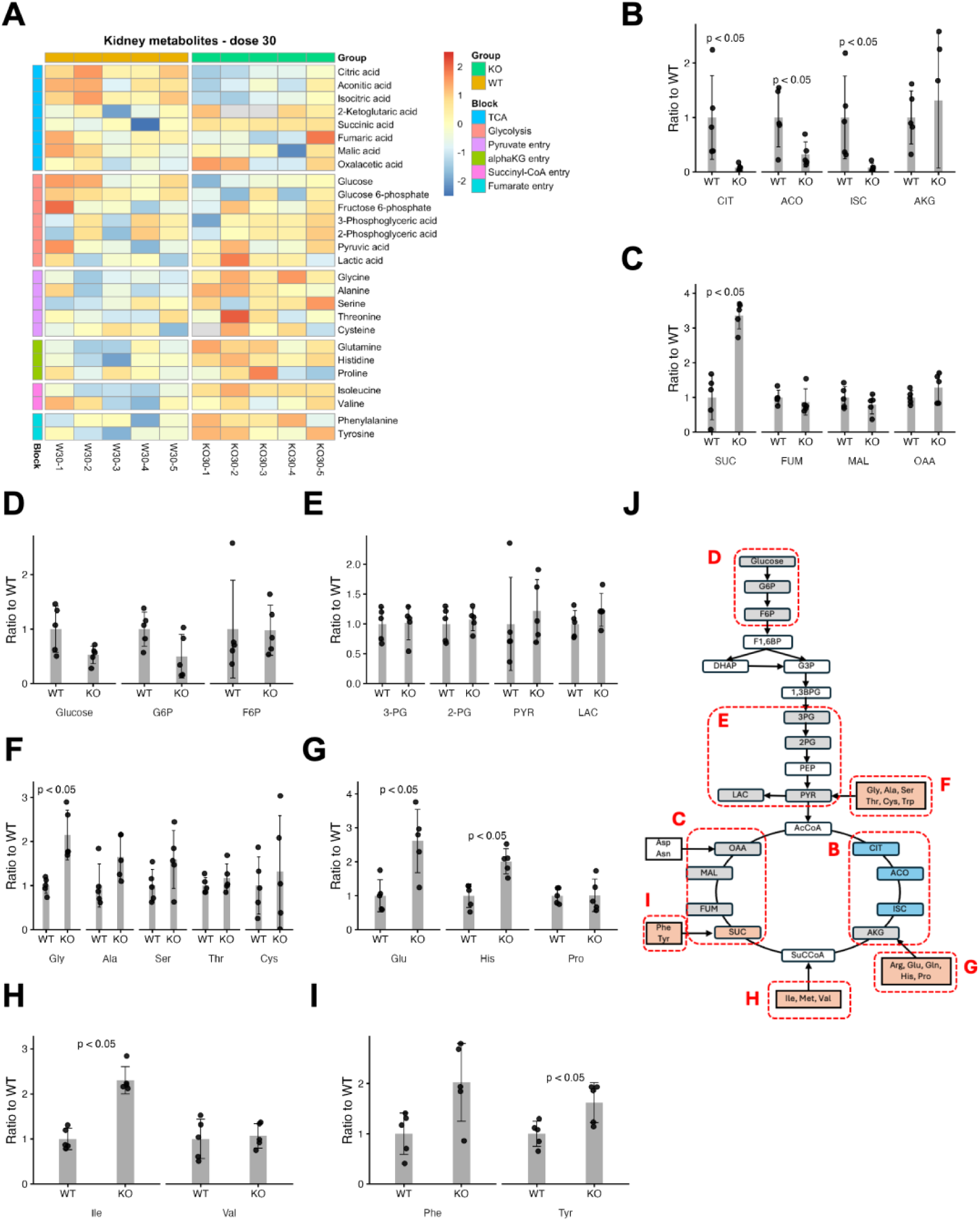
Disruption of the tricarboxylic acid (TCA) cycle and increased anaplerosis in ApoM-knockout (KO) mice after cisplatin treatment. (A) Heatmap comparing metabolites related to the TCA cycle, glycolysis, and anaplerosis between wild-type and ApoM-KO mice. (B, C) Comparison of TCA cycle-related metabolites. (D, E) Comparison of glycolysis-related metabolites. (F–I) Comparison of anaplerosis-related metabolites. (J) Schematic summary of metabolic changes.

Moreover, among amino acids involved in anaplerosis, the levels of glycine, glutamate, histidine, isoleucine, and tyrosine were significantly increased in KO mice in the Cis 30 group (**Figure 4F–I**), whereas no significant differences were observed in the Cis 15 group (**Supplementary Figure 2F–I**). The modulations of the metabolic maps for the Cis 15 and Cis 30 groups are shown in **Supplementary Figure 2J** and **Figure 4J**, respectively. These findings suggest alterations in TCA cycle and anaplerotic metabolism in KO mice in the Cis 30 group.

### At baseline, ApoM KO was associated with reduced expression of injury/remodeling-related and glucocorticoid receptor-related genes

To investigate baseline effects of ApoM deficiency, bulk RNA-seq of kidney tissues was performed. Overall, 44 genes were downregulated, and 39 genes were upregulated (**Figure 5A**). To confirm these findings, we performed RT-qPCR using renal and liver tissues (**Supplementary Table 5**). Based on these results, we focused on *Serpina3k* and *Zbtb16*, which were downregulated in both renal and liver tissues, to explore the systemic effects of ApoM KO. *Serpina3k* encodes a serine protease inhibitor linked to cellular injury responses and tissue remodeling [27,28], whereas *Zbtb16* is regulated by the glucocorticoid receptor and is involved in the control of cell state, differentiation, and proliferation [29,30]. In our RNA-seq data, canonical injury/remodeling-related genes and canonical glucocorticoid receptor-targeted genes also tended to be downregulated (**Figure 5B**, **5C**). Regulon analysis using CollecTRI also showed reduced inferred activity of RELA, an NF-κB subunit involved in inflammatory responses; HIF1A, a regulator of hypoxic stress responses; SMAD3, which is associated with fibrosis; and NR3C1, the glucocorticoid receptor (**Figure 5D**).

**Figure 5.**
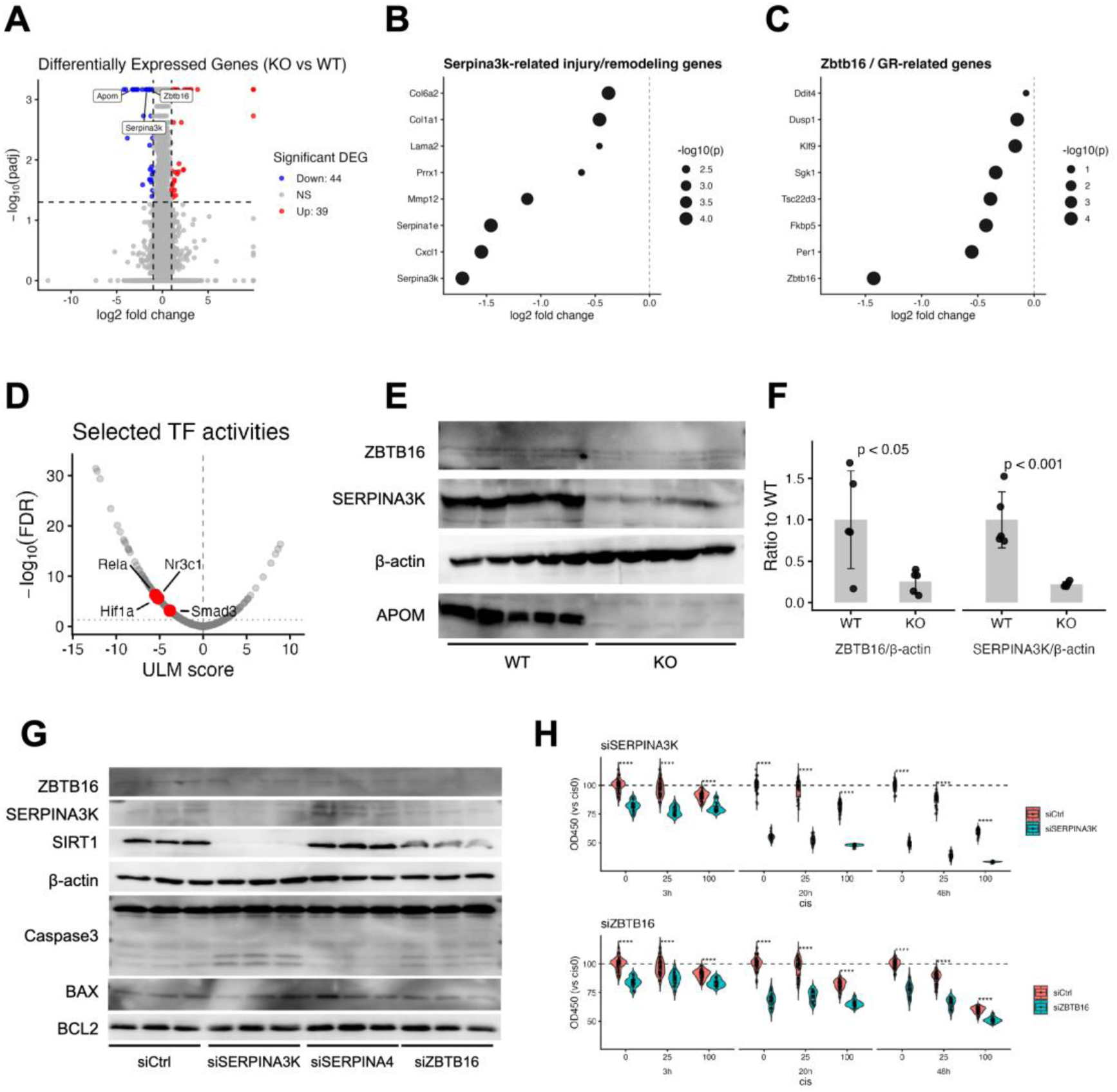
Transcriptomic and protein expression changes associated with ApoM deficiency and functional evaluation in HK-2 cells. (A) Volcano plot of differentially expressed genes in the kidney. (B, C) Dot plots showing the expression of *Serpina3k*, *Zbtb16*, and related genes. (D) Inferred transcription factor activity. (E) Representative western blot images of renal SERPINA3K and ZBTB16 expression in ApoM-knockout and wild-type mice following cisplatin administration (30 mg/kg). (F) Quantification of SERPINA3K and ZBTB16 expression. (G) Representative western blot images of HK-2 cells after the knockdown of SERPINA3K or ZBTB16. (H) CCK-8 assay after cisplatin treatment in HK-2 cells with knockdown of SERPINA3K, SERPINA4, or ZBTB16.

Consistent with these findings, ZBTB16 protein expression was significantly reduced in KO mice at baseline (**Supplementary Figure 3A, 3B**). Following cisplatin administration, SERPINA3K expression was significantly decreased in KO mice at both doses (15 and 30 mg/kg), whereas ZBTB16 expression was significantly reduced only at 30 mg/kg, with a nonsignificant downward trend at 15 mg/kg (Figure 5E, 5F; Supplementary Figure 3C, 3D).

### Effects of SERPINA3K and ZBTB16 knockdown on cisplatin-induced injury in HK-2 cells

To investigate the underlying mechanisms *in vitro*, we performed knockdown experiments in HK-2 cells followed by cisplatin treatment. Because human SERPINA4 lacks a functional mouse ortholog, we also examined SERPINA4 in a human cell system. Under baseline conditions, SERPINA3K and ZBTB16 knockdown resulted in decreased SIRT1 expression and increased cleaved caspase-3 levels, whereas SERPINA4 knockdown did not show the same changes (**Figure 5G**). To evaluate cell viability after treatment with cisplatin at 25 or 100 µM, temporal changes were assessed using a CCK-8 assay in HK-2 cells with knockdown of SERPINA3K or ZBTB16 (**Figure 5H**). Knockdown of either SERPINA3K or ZBTB16 reduced cell viability under baseline conditions, and cell viability remained significantly lower after cisplatin treatment compared with control cells.

### ApoM overexpression did not attenuate cisplatin nephropathy

Finally, we assessed whether ApoM overexpression was protective (**Figure 6A**). Circulating hApoM levels were increased in mice treated with the adenoviral vector encoding hApoM (**Figure 6B**). Serum creatinine levels did not differ significantly among the three groups (**Figure 6C**). Histological examination revealed proximal tubular injury in all three groups, with no apparent difference among the groups (**Figure 6D**).

**Figure 6.**
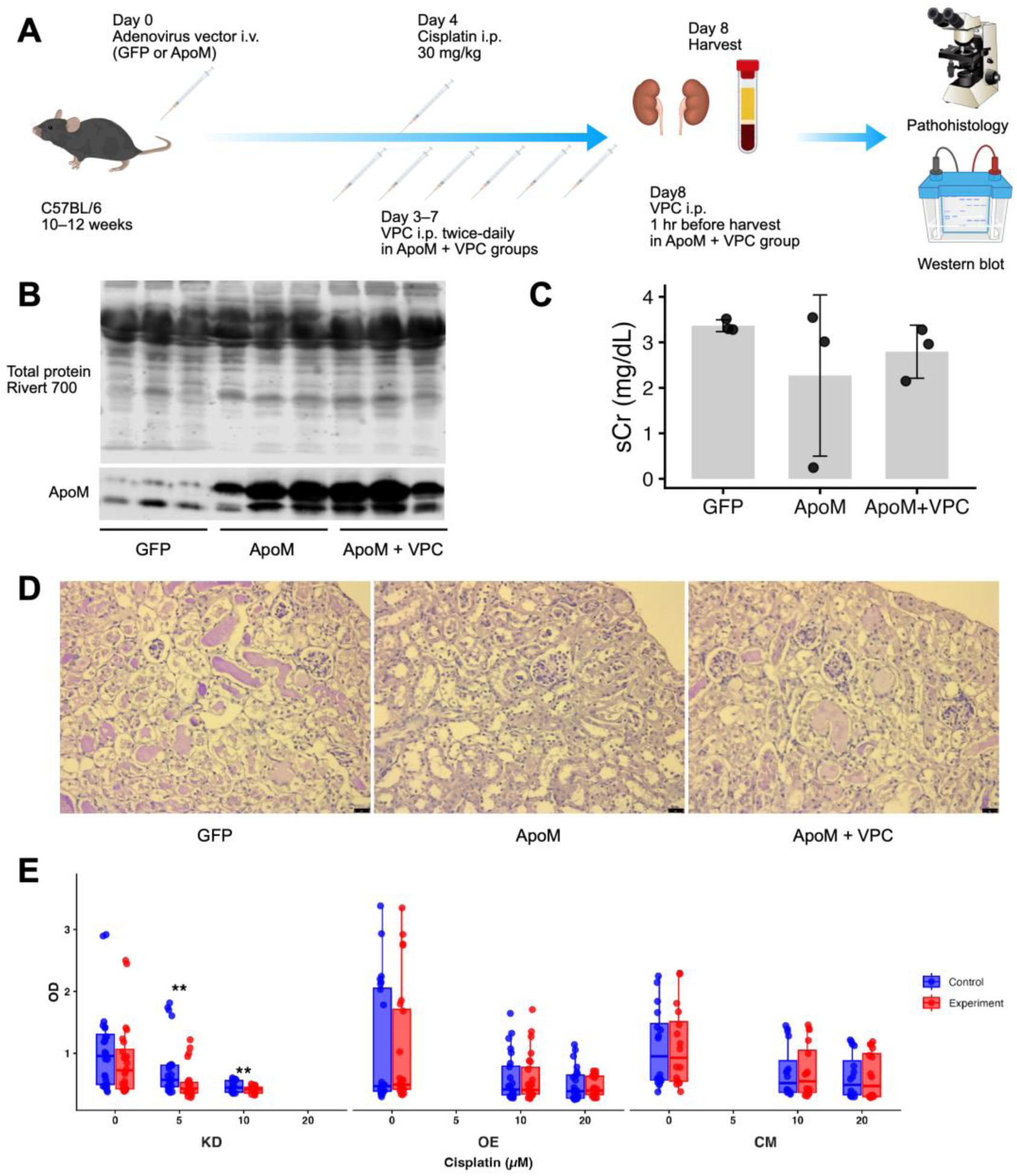
Effects of ApoM overexpression on cisplatin-induced nephropathy in mice and cisplatin-induced injury in HK-2 cells. (A) Experimental scheme. (B) Representative western blot showing ApoM overexpression. (C) Serum creatinine levels. (D) Representative periodic acid-Schiff-stained images of the renal cortex. (E) CCK-8 assay after cisplatin treatment in HK-2 cells with ApoM knockdown, ApoM overexpression, or conditioned medium derived from HepG2 cells.

To validate these results *in vitro*, we performed experiments using HK-2 cells. Although ApoM knockdown reduced cell viability following cisplatin treatment, no rescue effect was observed with ApoM overexpression in HK-2 cells or with the administration of the conditioned medium (**Figure 6E**).

## Discussion

In this study, serum ApoM levels were decreased in critically ill patients with AKI-D and were associated with MAKE90. Systemic ApoM knockout in mice exacerbated cisplatin-induced AKI. In the kidney, ApoM deficiency was associated with attenuated Akt activation, alterations in markers of apoptosis and mitochondrial homeostasis, and changes in metabolites related to the TCA cycle and anaplerosis. ApoM KO was also associated with reduced baseline expression of genes involved in cellular injury responses, tissue remodeling, and glucocorticoid-related pathways, which may have contributed to the exacerbation of cisplatin-induced kidney injury. However, systemic ApoM overexpression did not provide additional protection against cisplatin nephropathy. Together, these findings suggest that ApoM may have a permissive or homeostatic role in endogenous kidney protection rather than a dose-dependent pharmacological protective effect, particularly in conditions associated with reduced ApoM levels.

The decrease in serum ApoM in critically ill patients with AKI-D agrees with previous findings in sepsis, where ApoM levels were associated with disease severity.[18] Notably, lower serum ApoM levels were significantly associated with renal non-recovery, but not with mortality, in the multinomial logistic regression analysis. These findings suggest that serum ApoM may serve as a candidate biomarker for adverse renal outcomes in patients with AKI-D. However, serum ApoM levels were not reduced in cisplatin-induced AKI alone. Furthermore, a previous study conducted using a rat ischemia–reperfusion model reported a transient increase in serum ApoM 2 hours after injury and an increase in urinary ApoM up to 6 hours, without a sustained decrease in serum ApoM.[31] These observations suggest that kidney injury alone may not fully account for the marked reduction in circulating ApoM observed in critically ill patients and that systemic pathophysiological changes associated with critical illness, such as inflammation and metabolic dysregulation, may also contribute. The cisplatin model allowed us to examine whether ApoM deficiency itself modifies susceptibility to kidney injury independent of the systemic conditions associated with reduced circulating ApoM in critical illness. In this context, ApoM KO exacerbated cisplatin-induced AKI. These findings raise the possibility that reduced ApoM may not simply reflect the severity of systemic illness but may also contribute to increased susceptibility to kidney injury.

The aggravated kidney injury in ApoM-KO mice was accompanied by reduced Akt phosphorylation, an increased BAX/BCL-2 ratio, and decreased expression of mitochondrial regulatory proteins, including SIRT1 and PGC-1α. These findings are consistent with previous reports implicating ApoM-S1P signaling in the regulation of cell survival and mitochondrial homeostasis in proximal tubular epithelial cells.[13,32] Metabolomic analyses revealed changes suggestive of altered TCA cycle and anaplerotic metabolism in ApoM-KO mice, although it remains unclear whether these changes represent a direct metabolic effect of ApoM deficiency or a consequence of more severe kidney injury. The finding that ApoM KO reduced the baseline expression of genes related to injury responses, such as *Serpina3k*, and of the glucocorticoid receptor-related factor *Zbtb16*, has not been previously reported. These findings identify potential molecular pathways associated with ApoM deficiency, although their functional significance and relationship to ApoM-S1P signaling remain unclear. Further studies are required to clarify the precise molecular pathways involved.

Although ApoM deficiency aggravated kidney injury, systemic ApoM overexpression did not confer additional protection against cisplatin nephropathy. Similarly, ApoM overexpression or exogenous administration of ApoM-containing conditioned medium did not improve cisplatin-induced injury in HK-2 cells. Taken together, these findings suggest that ApoM may have a permissive or homeostatic role in endogenous tissue protection rather than a dose-dependent pharmacological protective effect. Maintaining physiological ApoM availability may be important for kidney resilience, whereas increasing ApoM above physiological levels may not provide further protection. This interpretation is consistent with previous reports showing that proximal tubule-specific ApoM overexpression did not protect against cisplatin nephropathy.[17] Although ApoM deficiency was associated with reduced SERPINA3K and ZBTB16 expression, whether these changes are mediated by ApoM–S1P signaling or alternative pathways remains unclear and warrants further investigation.

This study has several limitations. First, the clinical analysis was a post hoc analysis of a single-center retrospective observational cohort and was restricted to patients with AKI-D. The relatively small sample size, exclusion of patients without available 90-day outcome data, and potential residual confounding, particularly by illness severity, may limit the interpretation and generalizability of the clinical findings. Further studies are needed to evaluate ApoM in other disease populations, assess its longitudinal changes over the course of illness, and clarify the potential influence of renal replacement therapy on serum ApoM levels. Second, the experimental model employed in this study was cisplatin-induced AKI, which does not recapitulate the complex systemic pathophysiology of critical illness in humans. However, this model allowed us to examine ApoM deficiency outside the context of critical illness. We also did not measure circulating or renal platinum concentrations and therefore cannot exclude altered cisplatin pharmacokinetics or renal accumulation in ApoM-KO mice. Whether reduced circulating ApoM directly contributes to adverse kidney outcomes in human critical illness remains to be established. Finally, although we identified several candidate genes and pathways related to previously unrecognized aspects of ApoM biology, the underlying molecular mechanisms remain unclear. Further studies are required to clarify the clinical and biological significance of ApoM in critical illness.

## Conclusion

Serum ApoM levels were decreased in patients with AKI-D and were independently associated with MAKE90. ApoM deficiency aggravated cisplatin-induced kidney injury, whereas systemic ApoM overexpression did not provide additional protection. These findings suggest that ApoM may have a homeostatic role in kidney protection and that reduced circulating ApoM may contribute to increased susceptibility to kidney injury. Transcriptomic and metabolomic analyses identified potential molecular pathways associated with ApoM deficiency, although their functional significance and relationship to ApoM–S1P signaling remain to be elucidated.

## Supporting information

Uncropped Western Blot Images

## Data Sharing Statement

The data supporting the findings of this study are available from the corresponding author upon reasonable request. RNA sequencing data have been deposited in the Gene Expression Omnibus under accession number GSE334993 and will be made publicly available upon publication.

## Acknowledgments

Parts of this work were presented in abstract form at the World Congress of Nephrology (WCN’26), Yokohama, Japan, March 28–31, 2026.

## Author Contributions

Conceptualization: M.K.; Methodology: H.N., T.Y., and M.K.; Investigation: H.N. and M.K.; Formal analysis: H.N., T.Y., and M.K.; Data curation: H.N., T.Y., and M.K.; Resources: I.O., T.S., and Y.Y.; Visualization: H.N. and M.K.; Writing – original draft: H.N.; Writing – review and editing: H.N., T.Y., K.D. and M.K.; Supervision: Y.Y. and M.K.; Project administration: Y.Y. and M.K.; Funding acquisition: M.K.

