## Supplementary Information for "Apolipoprotein M in severe acute kidney injury and a murine model of cisplatin-induced kidney injury"


#### Supplementary file


**STROBE checklist ... Page 2**

**ARRIVE checklist ... Page 3**

**Supplementary Methods ... Page 5**

**Supplementary Table 1. Antibodies and reagents used in this study ... Page 6**

**Supplementary Table 2. Baseline characteristics of patients stratified by 90-day mortality ... Page 7**

**Supplementary Table 3. Baseline characteristics of patients stratified by MAKE90 ... Page 8**

**Supplementary Table 4. Baseline characteristics of patients stratified by quartiles in healthy subjects ... Page 9**

**Supplementary Figure 1. Molecular changes in the 15 mg/kg cisplatin-induced AKI model ... Page 10**

**Supplementary Figure 2. Metabolic changes in the 15 mg/kg cisplatin-induced AKI model ... Page 11**

**Supplementary Table 5. Baseline gene expression changes in the liver and kidney after ApoM knockout assessed by RT-qPCR ... Page 12**

**Supplementary Figure 3. Renal expression of target proteins at baseline and after cisplatin administration (15 mg/kg) ... Page 13**

### STROBE checklist

| | Item No | Recommendation | Assessment |
|---|---|---|---|
| **Title and abstract** | 1 | (*a*) Indicate the study’s design with a commonly used term in the title or the abstract | Yes |
| | | (*b*) Provide in the abstract an informative and balanced summary of what was done and what was found | Yes |
| **Introduction** | | | |
| Background/rationale | 2 | Explain the scientific background and rationale for the investigation being reported | Yes |
| Objectives | 3 | State specific objectives, including any prespecified hypotheses | Yes |
| **Methods** | | | |
| Study design | 4 | Present key elements of study design early in the paper | Yes |
| Setting | 5 | Describe the setting, locations, and relevant dates, including periods of recruitment, exposure, follow-up, and data collection | Yes |
| Participants | 6 | (*a*) Give the eligibility criteria, and the sources and methods of selection of participants. Describe methods of follow-up | Yes |
| | | (*b*) For matched studies, give matching criteria and number of exposed and unexposed | Not applicable |
| Variables | 7 | Clearly define all outcomes, exposures, predictors, potential confounders, and effect modifiers. Give diagnostic criteria, if applicable | yes |
| Data sources/ measurement | 8* | For each variable of interest, give sources of data and details of methods of assessment (measurement). Describe comparability of assessment methods if there is more than one group | Yes |
| Bias | 9 | Describe any efforts to address potential sources of bias | Yes |
| Study size | 10 | Explain how the study size was arrived at | Yes |
| Quantitative variables | 11 | Explain how quantitative variables were handled in the analyses. If applicable, describe which groupings were chosen and why | Yes |
| Statistical methods | 12 | (*a*) Describe all statistical methods, including those used to control for confounding | Yes |
| | | (*b*) Describe any methods used to examine subgroups and interactions | Not performed |
| | | © Explain how missing data were addressed | Yes |
| | | (*d*) If applicable, explain how loss to follow-up was addressed | Yes |
| | | © Describe any sensitivity analyses | Not performed |
| **Results** | | | |
| Participants | 13* | (a) Report numbers of individuals at each stage of study—eg numbers potentially eligible, examined for eligibility, confirmed eligible, included in the study, completing follow-up, and analysed | Yes |
| | | (b) Give reasons for non-participation at each stage | Not applicable |
| | | © Consider use of a flow diagram | Not included |
| Descriptive data | 14* | (a) Give characteristics of study participants (eg demographic, clinical, social) and information on exposures and potential confounders | Yes |
| | | (b) Indicate number of participants with missing data for each variable of interest | Yes |
| | | © Summarise follow-up time (eg, average and total amount) | Yes |
| Outcome data | 15* | Report numbers of outcome events or summary measures over time | Yes |
| Main results | 16 | (*a*) Give unadjusted estimates and, if applicable, confounder-adjusted estimates and their precision (eg, 95% confidence interval). Make clear which confounders were adjusted for and why they were included | Yes |
| | | (*b*) Report category boundaries when continuous variables were categorized | Yes |
| | | © If relevant, consider translating estimates of relative risk into absolute risk for a meaningful time period | Not applicable |
| Other analyses | 17 | Report other analyses done—eg analyses of subgroups and interactions, and sensitivity analyses | Not applicable |
| **Discussion** | | | |
| Key results | 18 | Summarise key results with reference to study objectives | Yes |
| Limitations | 19 | Discuss limitations of the study, taking into account sources of potential bias or imprecision. Discuss both direction and magnitude of any potential bias | Yes |
| Interpretation | 20 | Give a cautious overall interpretation of results considering objectives, limitations, multiplicity of analyses, results from similar studies, and other relevant evidence | Yes |
| Generalisability | 21 | Discuss the generalisability (external validity) of the study results | Yes |
| **Other information** | | | |
| Funding | 22 | Give the source of funding and the role of the funders for the present study and, if applicable, for the original study on which the present article is based | Yes |

*Give information separately for exposed and unexposed groups.

### ARRIVE checklist

NOTE: Please save this file locally before filling in the table, DO NOT work on the file within your internet browser as changes will not be saved. Adobe Acrobat Reader (available free here) is recommended for completion.

ARRIVE

#### The ARRIVE guidelines 2.0: author checklist

##### The ARRIVE Essential 10

These items are the basic minimum to include in a manuscript. Without this information, readers and reviewers cannot assess the reliability of the findings.

| Item | | Recommendation | Section/line number, or reason for not reporting |
|---|---|---|---|
| **Study design** | 1 | For each experiment, provide brief details of study design including:<br>a. The groups being compared, including control groups. If no control group has been used, the rationale should be stated.<br>b. The experimental unit (e.g. a single animal, litter, or cage of animals). | Materials and Methods – Animal experiments<br><br>Materials and Methods – Animal experiments |
| **Sample size** | 2 | a. Specify the exact number of experimental units allocated to each group, and the total number in each experiment. Also indicate the total number of animals used.<br>b. Explain how the sample size was decided. Provide details of any *a priori* sample size calculation, if done. | Results; Figure legends<br><br>No a priori sample size calculation was performed. |
| **Inclusion and exclusion criteria** | 3 | a. Describe any criteria used for including and excluding animals (or experimental units) during the experiment, and data points during the analysis. Specify if these criteria were established *a priori*. If no criteria were set, state this explicitly.<br>b. For each experimental group, report any animals, experimental units or data points not included in the analysis and explain why. If there were no exclusions, state so.<br>c. For each analysis, report the exact value of *n* in each experimental group. | No a priori inclusion or exclusion criteria were established.<br><br>Results<br><br>Results |
| **Randomisation** | 4 | a. State whether randomisation was used to allocate experimental units to control and treatment groups. If done, provide the method used to generate the randomisation sequence.<br>b. Describe the strategy used to minimise potential confounders such as the order of treatments and measurements, or animal/cage location. If confounders were not controlled, state this explicitly. | Randomisation was not performed.<br><br>Methods – Animal experiments |
| **Blinding** | 5 | Describe who was aware of the group allocation at the different stages of the experiment (during the allocation, the conduct of the experiment, the outcome assessment, and the data analysis). | Blinding was not performed. |
| **Outcome measures** | 6 | a. Clearly define all outcome measures assessed (e.g. cell death, molecular markers, or behavioural changes).<br>b. For hypothesis-testing studies, specify the primary outcome measure, i.e. the outcome measure that was used to determine the sample size. | Materials and Methods; Results<br><br>Materials and Methods – Animal experiments |
| **Statistical methods** | 7 | a. Provide details of the statistical methods used for each analysis, including software used.<br>b. Describe any methods used to assess whether the data met the assumptions of the statistical approach, and what was done if the assumptions were not met. | Materials and Methods – Statistical analysis<br><br>Materials and Methods – Statistical analysis |
| **Experimental animals** | 8 | a. Provide species-appropriate details of the animals used, including species, strain and substrain, sex, age or developmental stage, and, if relevant, weight.<br>b. Provide further relevant information on the provenance of animals, health/immune status, genetic modification status, genotype, and any previous procedures. | Materials and Methods – Animal experiments<br><br>Materials and Methods |
| **Experimental procedures** | 9 | For each experimental group, including controls, describe the procedures in enough detail to allow others to replicate them, including:<br>a. What was done, how it was done and what was used.<br>b. When and how often.<br>c. Where (including detail of any acclimatisation periods).<br>d. Why (provide rationale for procedures). | Materials and Methods<br><br>Materials and Methods<br><br>Materials and Methods<br><br>Materials and Methods |
| **Results** | 10 | For each experiment conducted, including independent replications, report:<br>a. Summary/descriptive statistics for each experimental group, with a measure of variability where applicable (e.g. mean and SD, or median and range).<br>b. If applicable, the effect size with a confidence interval. | Results<br><br>Not reported |

### ARRIVE checklist (continued)

#### The Recommended Set

These items complement the Essential 10 and add important context to the study. Reporting the items in both sets represents best practice.

| Item | | Recommendation | Section/line number, or reason for not reporting |
|---|---|---|---|
| **Abstract** | 11 | Provide an accurate summary of the research objectives, animal species, strain and sex, key methods, principal findings, and study conclusions. | Abstract |
| **Background** | 12 | a. Include sufficient scientific background to understand the rationale and context for the study, and explain the experimental approach. | Introduction |
| | | b. Explain how the animal species and model used address the scientific objectives and, where appropriate, the relevance to human biology. | Introduction; Discussion |
| **Objectives** | 13 | Clearly describe the research question, research objectives and, where appropriate, specific hypotheses being tested. | Introduction |
| **Ethical statement** | 14 | Provide the name of the ethical review committee or equivalent that has approved the use of animals in this study, and any relevant licence or protocol numbers (if applicable). If ethical approval was not sought or granted, provide a justification. | Materials and Methods – Animal experiments |
| **Housing and husbandry** | 15 | Provide details of housing and husbandry conditions, including any environmental enrichment. | Material and Methods – Animal experiments |
| **Animal care and monitoring** | 16 | a. Describe any interventions or steps taken in the experimental protocols to reduce pain, suffering and distress. | Material and Methods– Animal experiments |
| | | b. Report any expected or unexpected adverse events. | Results |
| | | c. Describe the humane endpoints established for the study, the signs that were monitored and the frequency of monitoring. If the study did not have humane endpoints, state this. | No humane endpoints were established. |
| **Interpretation/ scientific implications** | 17 | a. Interpret the results, taking into account the study objectives and hypotheses, current theory and other relevant studies in the literature. | Discussion |
| | | b. Comment on the study limitations including potential sources of bias, limitations of the animal model, and imprecision associated with the results. | Discussion – limitations paragraph |
| **Generalisability/ translation** | 18 | Comment on whether, and how, the findings of this study are likely to generalise to other species or experimental conditions, including any relevance to human biology (where appropriate). | Discussion |
| **Protocol registration** | 19 | Provide a statement indicating whether a protocol (including the research question, key design features, and analysis plan) was prepared before the study, and if and where this protocol was registered. | No protocol was registered. |
| **Data access** | 20 | Provide a statement describing if and where study data are available. | Data Availability Statement |
| **Declaration of interests** | 21 | a. Declare any potential conflicts of interest, including financial and non-financial. If none exist, this should be stated. | Conflict of Interest Statement |
| | | b. List all funding sources (including grant identifier) and the role of the funder(s) in the design, analysis and reporting of the study. | Funding |

NC 3Rs National Centre for the Replacement Refinement & Reduction of Animals in Research

www.ARRIVEguidelines.org

### Supplementary Methods

#### Details of bulk RNA sequencing

A 500-ng total RNA sample was treated with a NEBNext Poly(A) mRNA Magnetic Isolation Module (New England Biolabs Inc., Ipswich, MA, USA) to enrich poly-A mRNA and remove rRNA molecules. cDNA synthesis followed by transcriptome library preparation was performed with a NEBNext Ultra II Directional RNA Library Prep Kit for Illumina (New England Biolabs Inc.), where dUTP was incorporated in the process of the $2^{nd}$ strand cDNA synthesis, instead of dTTP, which blocks polymerase chain reaction (PCR) amplification against the $2^{nd}$ strand templates. This procedure made it possible to maintain the strandedness of the RNA transcripts. Ten-cycle PCR amplification was performed to increase library yield and incorporate sample barcodes into the library fragments. The transcriptome libraries obtained were quantified using a Qubit DNA Assay (Thermo Fisher Scientific), and their fragment size distribution was estimated using TapeStation D1000 ScreenTape (Agilent). The libraries were pooled and multiplexed at an equimolar amount each and loaded onto a next-generation sequencing platform, NovaSeq 6000 (Illumina, Inc., San Diego, CA, USA). Sequencing was performed according to the manufacturer’s instructions with a 150-bp paired-end configuration and yielded approximately 20 million paired-end reads per sample.

Image analysis and base calling were performed using software on the NovaSeq instrument. Demultiplexing and FASTQ generation were performed using a bcl2fastq2-based pipeline. Raw FASTQ data were further filtered to obtain clean reads by discarding low-quality reads, and adapter sequences were trimmed off. The reads were then mapped to the reference genome using HISAT2 software, and then gene-level read counts were generated from the annotated reference genes. Differential gene expression analysis between WT and ApoM-KO mice was performed using the DESeq2 Bioconductor package, which models count data based on the negative binomial distribution. Genes with an adjusted $P$ value $< 0.05$ were considered differentially expressed.

**Supplementary Table 1. Antibodies and reagents used in this study**

| **Reagent or resource** | **Source** | **Identifier** |
| --- | --- | --- |
| **Antibodies** | | |
| Mouse APOM antibody | GenScript | A04548 |
| Mouse anti-β-actin | MBL International | PM053 |
| Anti-phospho-Akt (Ser473) | Cell Signaling Technology | 4060 |
| Anti-total-Akt | Cell Signaling Technology | 9272 |
| Anti-caspase-3 | Cell Signaling Technology | 9662 |
| Anti-BCL-xl | Cell Signaling Technology | 2762 |
| Anti-BCL-2 | Cell Signaling Technology | 2876 |
| Anti-BAX | Cell Signaling Technology | 2772 |
| Anti-SIRT1 | Cell Signaling Technology | 9475 |
| Anti-PGC-1α | Abcam plc | ab54481 |
| Anti-TFAM | Proteintech Group Inc | 19998-1-AP |
| Anti-SERPINA3K | Proteintech Group Inc | 55480-1-AP |
| Anti-ZBTB16 | Santa Cruz Biotechnology | sc-28319 |
| IRDye 800CW goat anti-rabbit | LICOR | 926-32211 |
| IRDye 680LT goat anti-mouse | LICOR | 926-68020 |
| Revert 700 | LICOR | 926-11016 |

**Supplementary Table 2. Baseline characteristics of patients stratified by 90-day mortality**

| | Overall | Survivor | Non-survivor | p |
|---|---|---|---|---|
| **n** | 70 | 59 | 11 | |
| **Age, years** | 63.5 [50.2–75.8] | 61.0 [49.5–74.5] | 76.0 [60.0–79.5] | 0.191 |
| **Male, n (%)** | 53 (75.7) | 44 (74.6) | 9 (81.8) | 0.896 |
| **CRRT duration, days** | 3.0 [2.0–6.8] | 3.0 [2.0–6.0] | 5.0 [3.5–15.5] | 0.032 |
| **RRT duration, days** | 4.0 [2.0–11.0] | 3.0 [2.0–8.8] | 13.0 [6.5–22.5] | 0.005 |
| **MAKE90, n(%)** | 25 (35.7) | 14 (23.7) | 11 (100.0) | <0.001 |
| **Baseline Cr, mg/dL** | 1.2 [0.9–1.7] | 1.29 [0.94–1.70] | 1.03 [0.83–1.48] | 0.309 |
| **Baseline eGFR, mL/min/1.73$m^2$** | 45.9 [31.0–67.7] | 44.0 [29.5–69.4] | 54.4 [46.6–62.2] | 0.321 |
| **Serum ApoM, μg/mL** | 10.7 [7.7–14.2] | 10.7 [7.9–14.7] | 11.2 [6.5–13.6] | 0.657 |
| **BUN on day0, mg/dL** | 19.4 [13.0–31.3] | 19.3 [12.7–30.6] | 19.9 [13.7–32.2] | 0.872 |
| **Cr on day0, mg/dL** | 1.1 [0.8–1.7] | 1.10 [0.82–1.88] | 0.88 [0.65–1.06] | 0.060 |
| **eGFR on day0, mL/min/1.73$m^2$** | 52.7 [29.0–77.8] | 51.0 [27.1–75.3] | 57.7 [52.0–97.1] | 0.083 |
| **BUN on day1, mg/dL** | 29.2 [20.6–42.7] | 29.5 [20.8–42.3] | 26.8 [20.6–50.3] | 0.787 |
| **Cr on day1, mg/dL** | 1.6 [1.2–2.4] | 1.67 [1.18–2.45] | 1.18 [1.03–1.49] | 0.084 |
| **eGFR on day1, mL/min/1.73$m^2$** | 34.3 [22.2–46.7] | 30.3 [19.7–45.8] | 41.4 [34.5–58.0] | 0.114 |
| **BUN on day2, mg/dL** | 38.5 [26.4–52.6] | 38.9 [25.1–51.9] | 37.7 [27.4–62.6] | 0.659 |
| **Cr on day2, mg/dL** | 1.8 [1.2–2.4] | 1.91 [1.17–2.61] | 1.35 [1.23–1.66] | 0.205 |
| **eGFR on day2, mL/min/1.73$m^2$** | 30.3 [20.9–47.0] | 27.4 [19.3–47.5] | 34.6 [31.6–44.7] | 0.130 |
| **Urine volume on day0, mL** | 1625 [870–2206] | 1550 [846– 2204] | 1787 [1216–2643] | 0.717 |
| **Urine volume on day1, mL** | 1729 [1004–2486] | 1734 [1013–2584] | 1641 [693–2218] | 0.439 |
| **Urine volume on day2, mL** | 1930 [981–2639] | 1930[1159–2606] | 1838 [798–2781] | 0.739 |

Data are presented as the median [interquartile range], unless otherwise indicated.

CRRT, continuous renal replacement therapy; RRT, renal replacement therapy; MAKE, major adverse kidney events; Cr, creatinine; eGFR, estimated glomerular filtration rate; ApoM, apolipoprotein M; BUN, blood urea nitrogen.

**Supplementary Table 3. Baseline characteristics of patients stratified by MAKE90**

| | No MAKE90 | MAKE90 | p |
|---|---|---|---|
| **n** | 45 | 25 | |
| **Age, years** | 64.0 [49.0–75.0] | 61.0 [51.0–77.0] | 0.783 |
| **Male, n (%)** | 34 (75.6) | 19 (76.0) | 1.000 |
| **CRRT duration, days** | 3.0 [2.0–6.0] | 4.0 [2.0–11.0] | 0.080 |
| **RRT duration, days** | 2.5 [2.0–6.0] | 19.0 [4.0–45.0] | <0.001 |
| **Mortality at day90, n(%)** | 0 (0.0) | 11 (44.0) | <0.001 |
| **Baseline Cr, mg/dL** | 1.24 [0.96–1.74] | 1.18 [0.91–1.52] | 0.624 |
| **Baseline eGFR, mL/min/1.73$m^2$** | 45.2 [29.4–69.3] | 51.1 [34.1–62.2] | 0.690 |
| **Serum ApoM, μg/mL** | 11.0 [9.3–15.6] | 8.5 [6.0–13.0] | 0.024 |
| **BUN on day0, mg/dL** | 20.1 [12.8–32.1] | 17.7 [13.4–28.4] | 0.686 |
| **Cr on day0, mg/dL** | 1.14 [0.86–1.76] | 0.99 [0.78–1.13] | 0.192 |
| **eGFR on day0, mL/min/1.73$m^2$** | 47.4 [27.2–73.0] | 55.6 [40.7–80.1] | 0.242 |
| **BUN on day1, mg/dL** | 29.2 [20.3–42.6] | 28.8 [22.3–44.5] | 0.786 |
| **Cr on day1, mg/dL** | 1.70 [1.18–2.40] | 1.42 [1.14–2.29] | 0.650 |
| **eGFR on day1, mL/min/1.73$m^2$** | 31.4 [22.2–45.8] | 35.6 [26.0–47.5] | 0.772 |
| **BUN on day2, mg/dL** | 39.1 [24.3–51.7] | 36.0 [28.6–60.4] | 0.642 |
| **Cr on day2, mg/dL** | 1.87 [1.18–2.50] | 1.48 [1.22–2.32] | 0.854 |
| **eGFR on day2, mL/min/1.73$m^2$** | 25.3 [20.7–47.2] | 31.1 [26.1–45.6] | 0.723 |
| **Urine volume on day0, mL** | 1785 [1215–2237] | 1438 [307–2135] | 0.115 |
| **Urine volume on day1, mL** | 1877 [1193–2778] | 1298 [263–2168] | 0.013 |
| **Urine volume on day2, mL** | 1829 [1255–2533] | 2195 [770–2830] | 0.915 |

Data are presented as the median [interquartile range], unless otherwise indicated.

CRRT, continuous renal replacement therapy; RRT, renal replacement therapy; MAKE, major adverse kidney events; Cr, creatinine; eGFR, estimated glomerular filtration rate; ApoM, apolipoprotein M; BUN, blood urea nitrogen.

**Supplementary Table 4. Baseline characteristics of patients stratified by quartiles in healthy subjects**

| | **Q1** | **Q2** | **Q3** | |
|---|---|---|---|---|
| | **<15.85 μg/mL** | **15.85–19.81 μg/mL** | **19.82–27.74 μg/mL** | **p** |
| **n** | 60 | 6 | 4 | |
| **Age, years** | 65.5 [51.0–76.0] | 49.0 [43.8–69.2] | 61.0 [49.5–65.5] | 0.44 |
| **Male, n (%)** | 45 (75.0) | 5 (83.3) | 3 (75.0) | 0.90 |
| **CRRT duration, days** | 3.0 [2.0–7.0] | 3.5 [2.2–5.5] | 2.5 [2.0–4.8] | 0.99 |
| **RRT duration, days** | 4.0 [2.0–12.0] | 3.5 [2.2–5.5] | 7.0 [2.0–12.8] | 0.84 |
| **Mortality at day90, n(%)** | 10 (16.7) | 1 (16.7) | 0 (0.0) | 0.67 |
| **MAKE90** | 24 (40.0) | 1 (16.7) | 0 (0.0) | 0.16 |
| **Baseline Cr, mg/dL** | 1.2 [0.9–1.7] | 1.2 [1.1–1.3] | 1.3 [1.1–1.4] | 1.00 |
| **Baseline eGFR, mL/min/1.73$m^2$** | 44.8 [29.6–69.9] | 53.2 [39.0–59.2] | 47.8 [37.8–60.1] | 0.93 |
| **BUN on day0, mg/dL** | 19.4 [12.7–32.7] | 20.9 [14.8–34.5] | 18.2 [14.2–22.0] | 0.74 |
| **Cr on day0, mg/dL** | 1.1 [0.8–1.9] | 1.0 [0.9–1.1] | 1.1 [0.8–1.4] | 1.00 |
| **eGFR on day0, mL/min/1.73$m^2$** | 52.0 [27.1–80.8] | 59.3 [47.0–69.1] | 54.6 [48.7–60.7] | 0.83 |
| **BUN on day1, mg/dL** | 29.8 [21.4–43.5] | 23.6 [18.4–53.7] | 22.9 [18.2–28.9] | 0.55 |
| **Cr on day1, mg/dL** | 1.6 [1.1–2.5] | 1.4 [1.1–1.9] | 1.6 [1.3–1.8] | 0.84 |
| **eGFR on day1, mL/min/1.73$m^2$** | 34.3 [18.8–46.2] | 37.5 [29.7–58.1] | 36.7 [30.4–43.8] | 0.64 |
| **BUN on day2, mg/dL** | 38.6 [26.1–52.8] | 28.2 [24.6–65.2] | 40.0 [35.8–45.1] | 0.92 |
| **Cr on day2, mg/dL** | 1.8 [1.2–2.6] | 1.4 [1.0–2.0] | 2.0 [1.6–2.2] | 0.59 |
| **eGFR on day2, mL/min/1.73$m^2$** | 30.4 [19.2–44.2] | 37.8 [27.2–57.8] | 21.5 [21.4–35.0] | 0.48 |
| **Urine volume on day0, mL** | 1658 [848–2157] | 1562 [1284–2071] | 2193 [446–3970] | 0.93 |
| **Urine volume on day1, mL** | 1673 [996–2393] | 2832 [2386–3116] | 906 [838–2281] | 0.11 |
| **Urine volume on day2, mL** | 1805 [925–2686] | 2215 [2135–2351] | 995 [835–1803] | 0.47 |

Data are presented as the median [interquartile range], unless otherwise indicated.

CRRT, continuous renal replacement therapy; RRT, renal replacement therapy; MAKE, major adverse kidney events; eGFR, estimated glomerular filtration rate; BUN, blood urea nitrogen; Cr, creatinine.

### Supplementary Figure 1. Molecular changes in the 15 mg/kg cisplatin-induced AKI model

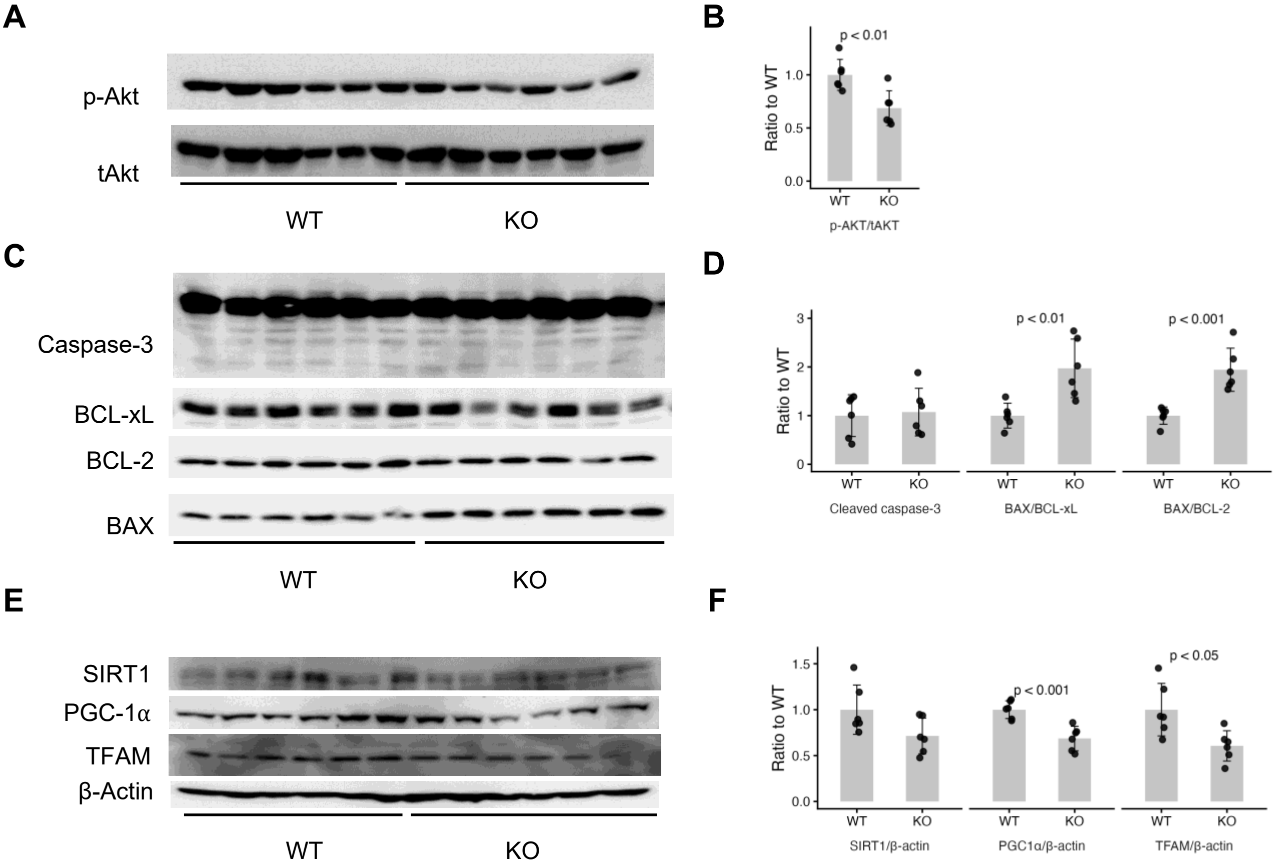

### Supplementary Figure 2. Metabolic changes in the 15 mg/kg cisplatin-induced AKI model

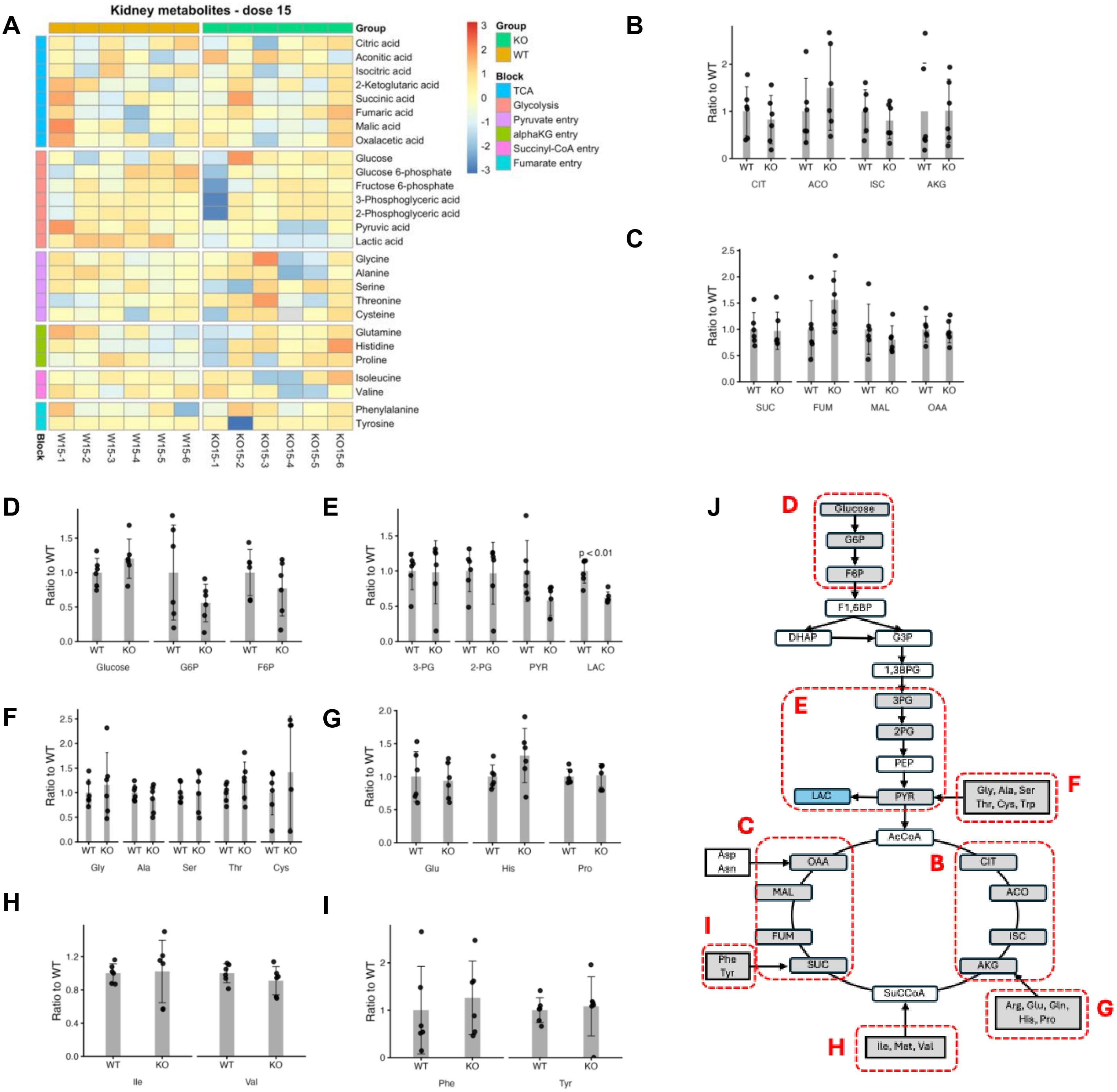

### Supplementary Table 5. Baseline gene expression changes in the liver and kidney after ApoM knockout assessed by RT-qPCR

| | Liver | | Kidney | |
|---|---|---|---|---|
| | KO/WT | p-value | KO/WT | p-value |
| *Serpina3k* | 0.857572 | 0.04289 | 0.273469 | 0.010116 |
| *Id1* | 1.987164 | 0.07447 | 0.539626 | 0.000482 |
| *Auts2* | 0.72569 | 0.20285 | 0.735661 | 0.046776 |
| *Fabp1* | 0.827077 | 0.17168 | 0.476549 | 0.022093 |
| *Serpinb8* | 0.837223 | 0.519929 | 0.712413 | 0.018801 |
| *Mup3* | 1.100702 | 0.631739 | 0.329737 | 0.020185 |
| *Egf* | 1.021876 | 0.94117 | 0.746406 | 0.040913 |
| *Dbp* | 0.560207 | 0.140133 | 0.502472 | 0.012104 |
| *Igfbp1* | 0.472958 | 0.038692 | 2.941106 | 0.003 |
| *Cyp3a11* | 1.00457 | 0.981555 | 0.229161 | 0.026715 |
| *Mest* | 0.800825 | 0.225607 | 0.677427 | 0.032646 |
| *Zbtb16* | 0.517962 | 0.00574 | 0.425172 | 0.036282 |
| *Hspa1a* | 1.040413 | 0.893444 | 0.198777 | 0.016252 |
| *Fcrls* | 1.85365 | 0.378052 | 3.346035 | 0.023288 |
| *Ighm* | 0.911061 | 0.723465 | 2.891446 | 0.048934 |
| *Erdr1* | 0.283154 | 0.026262 | 0.31939 | 0.017133 |

KO/WT indicates the fold change in relative mRNA expression in KO mice compared with WT mice. Genes showing significant differences in kidney tissues are listed, along with their corresponding expression changes in liver tissue.

KO, knockout; WT, wild-type.

**Supplementary Figure 3. Renal expression of target proteins at baseline and after cisplatin administration (15 mg/kg)**

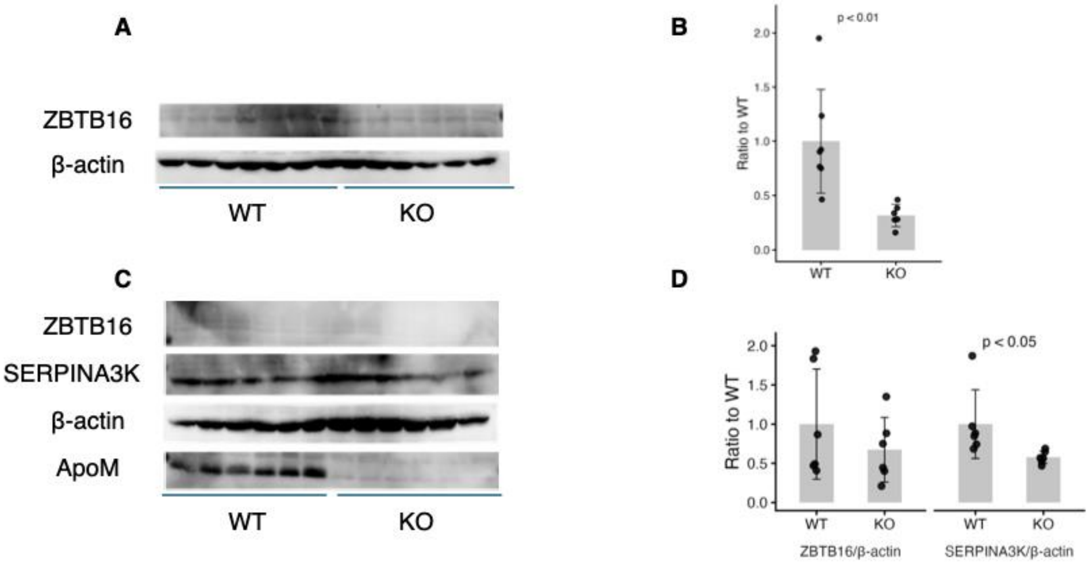


(A, B) Renal ZBTB16 protein expression at baseline. (C, D) Renal SERPINA3K and ZBTB16 protein expression after cisplatin administration (15 mg/kg).
