## Supplementary material for "Apolipoprotein M in severe acute kidney injury and a murine model of cisplatin-induced kidney injury": Uncropped Western Blot Images

### Figure 1E

Ponceau S

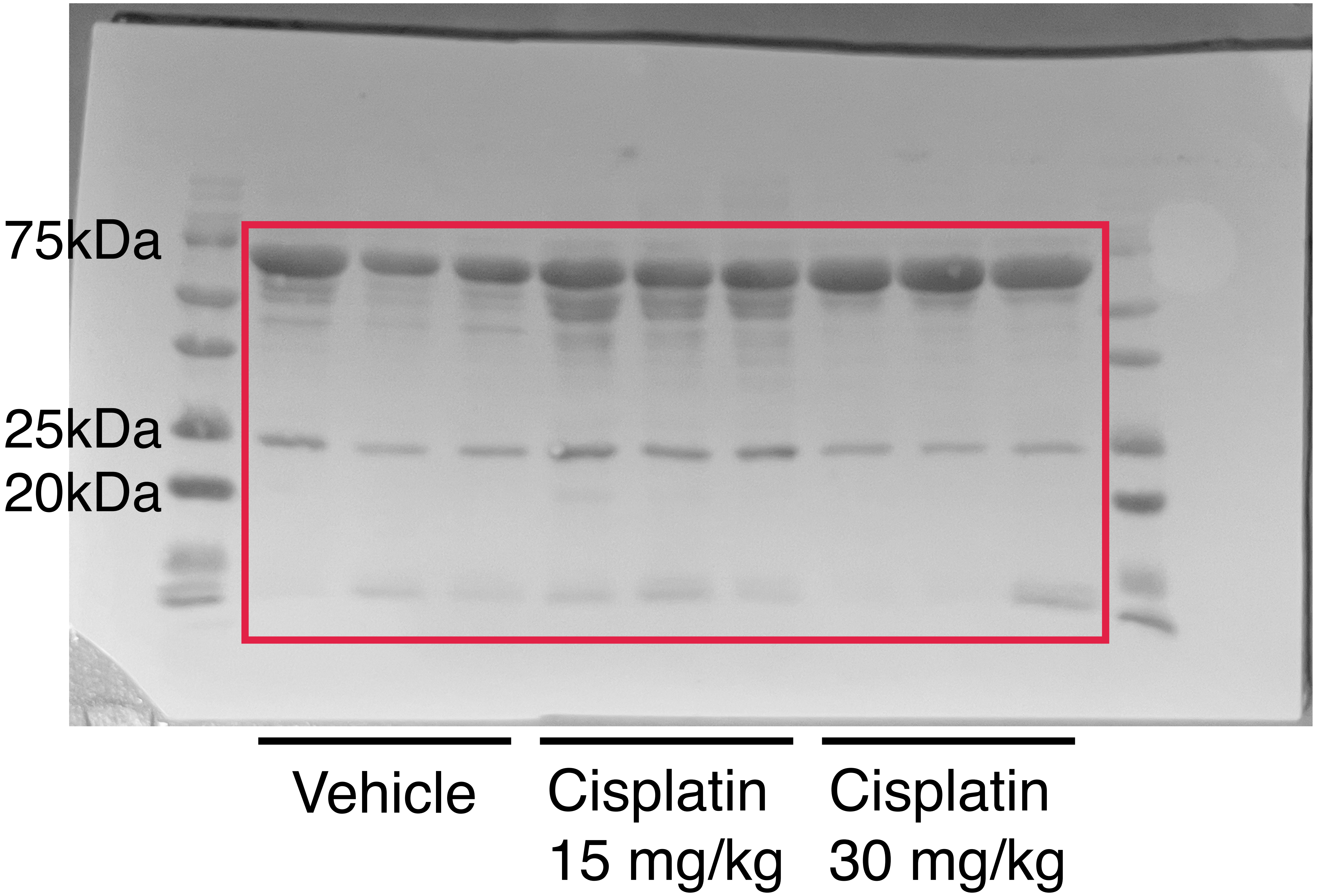


ApoM

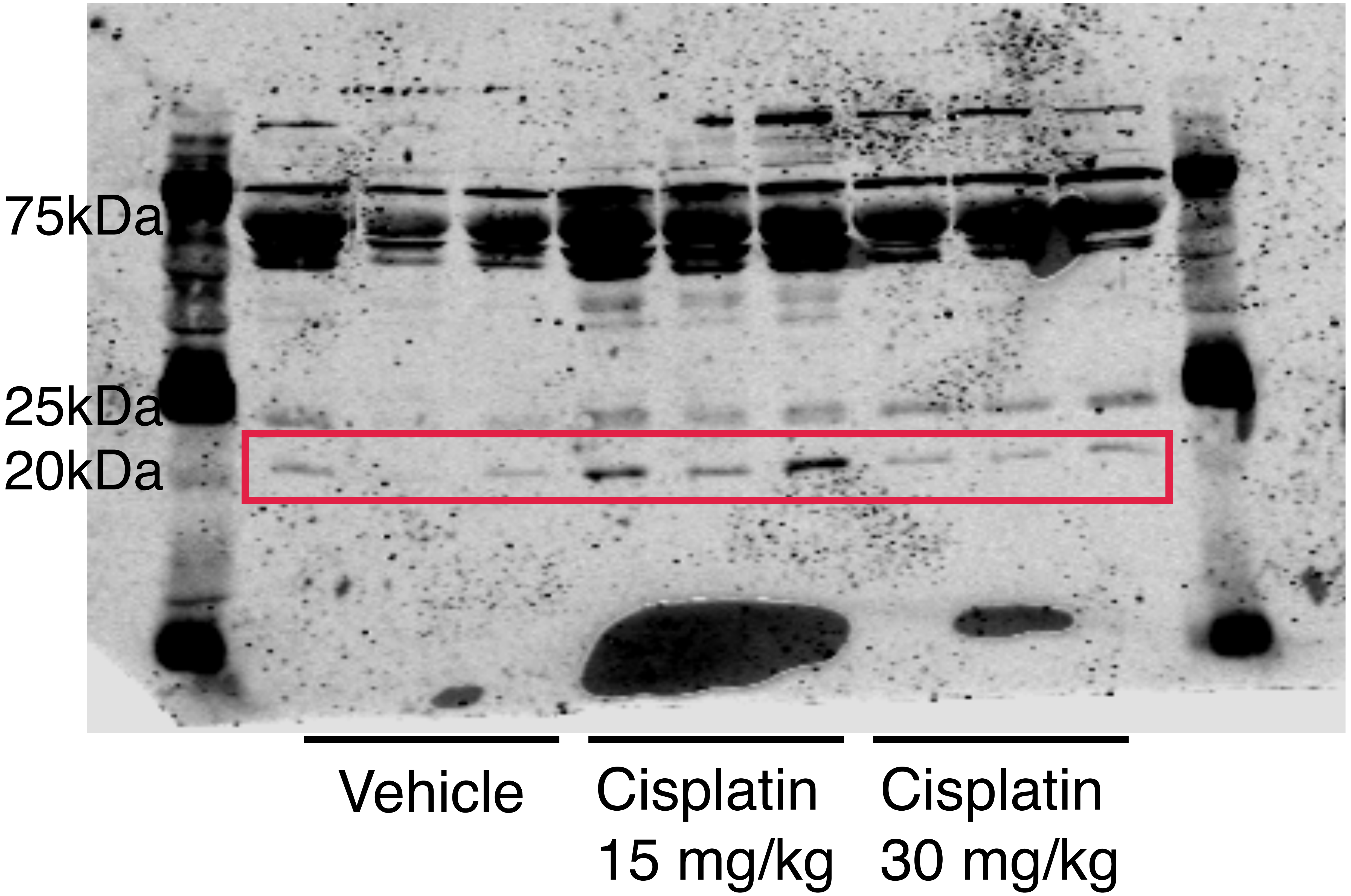

### Figure 3A

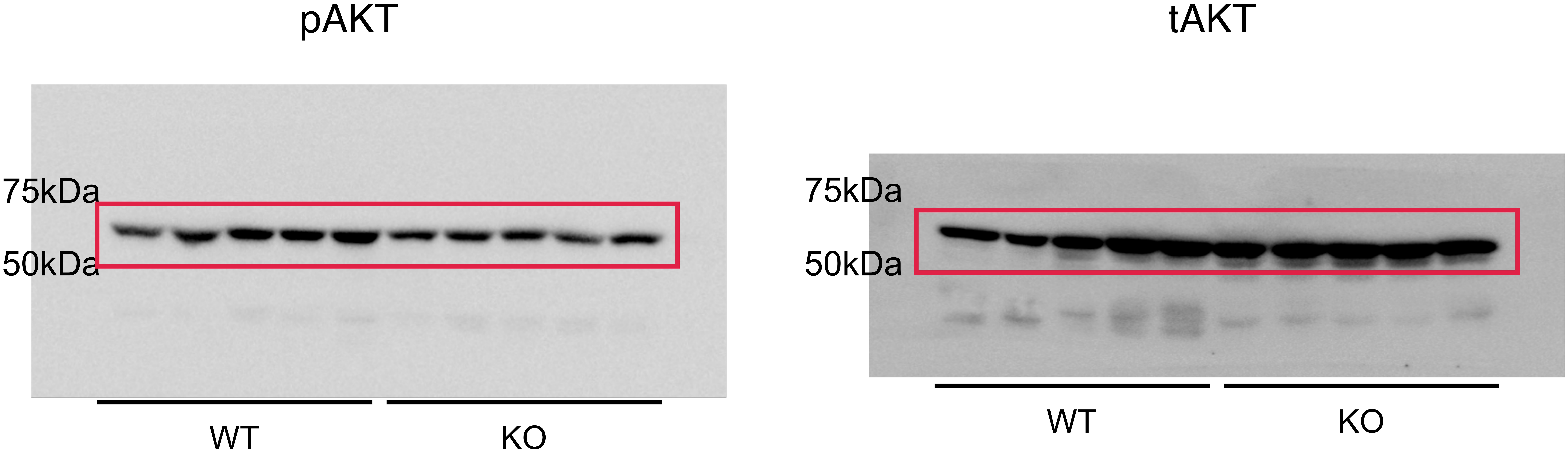



Molecular weight markers were used during electrophoresis but were not captured in the acquired image.

### Figure 3C

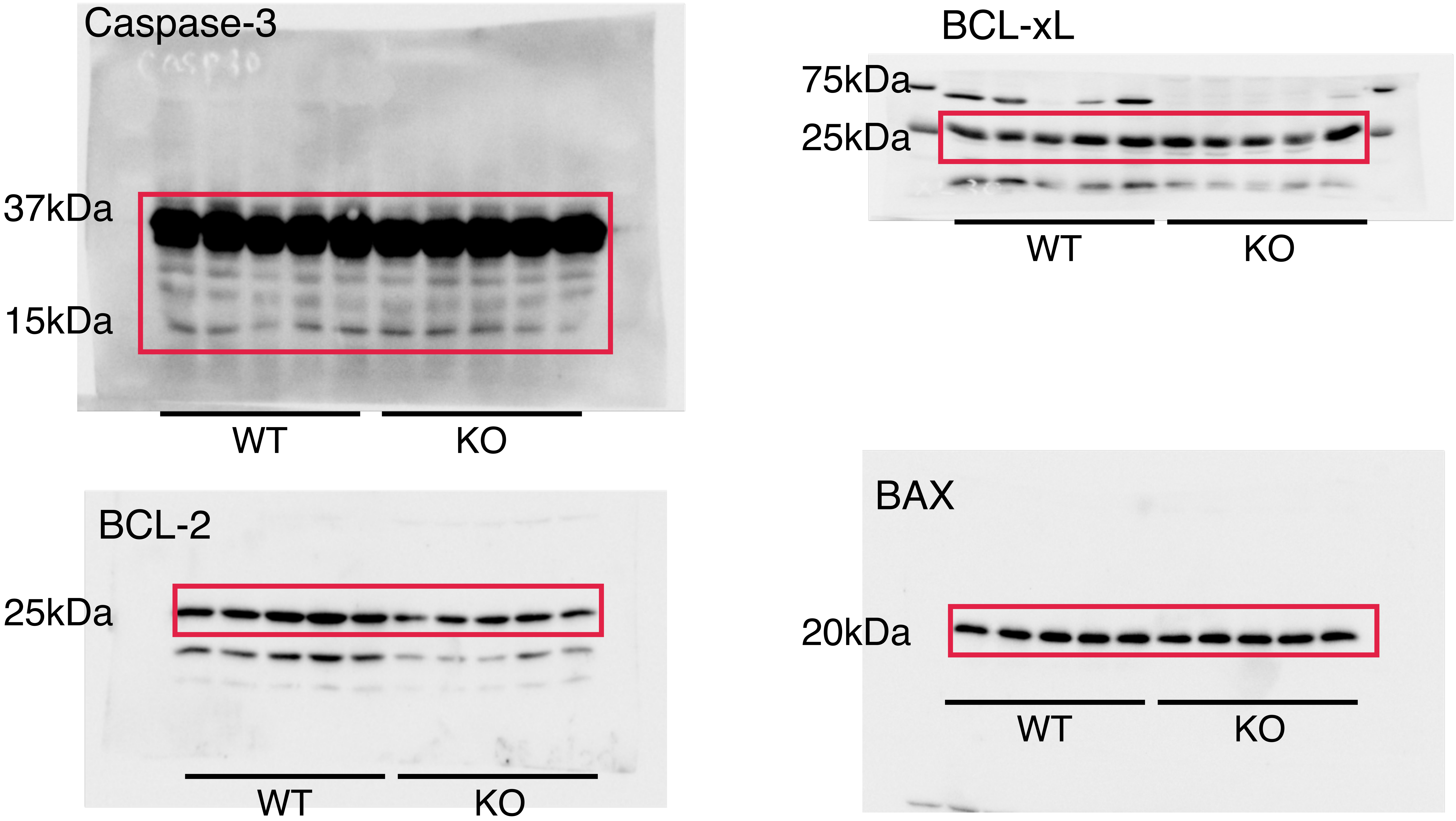


Caspase-3
CASP3
37kDa
15kDa
WT
KO
BCL-xL
75kDa
25kDa
WT
KO
BCL-2
25kDa
WT
KO
BAX
20kDa
WT
KO

### Figure 3E

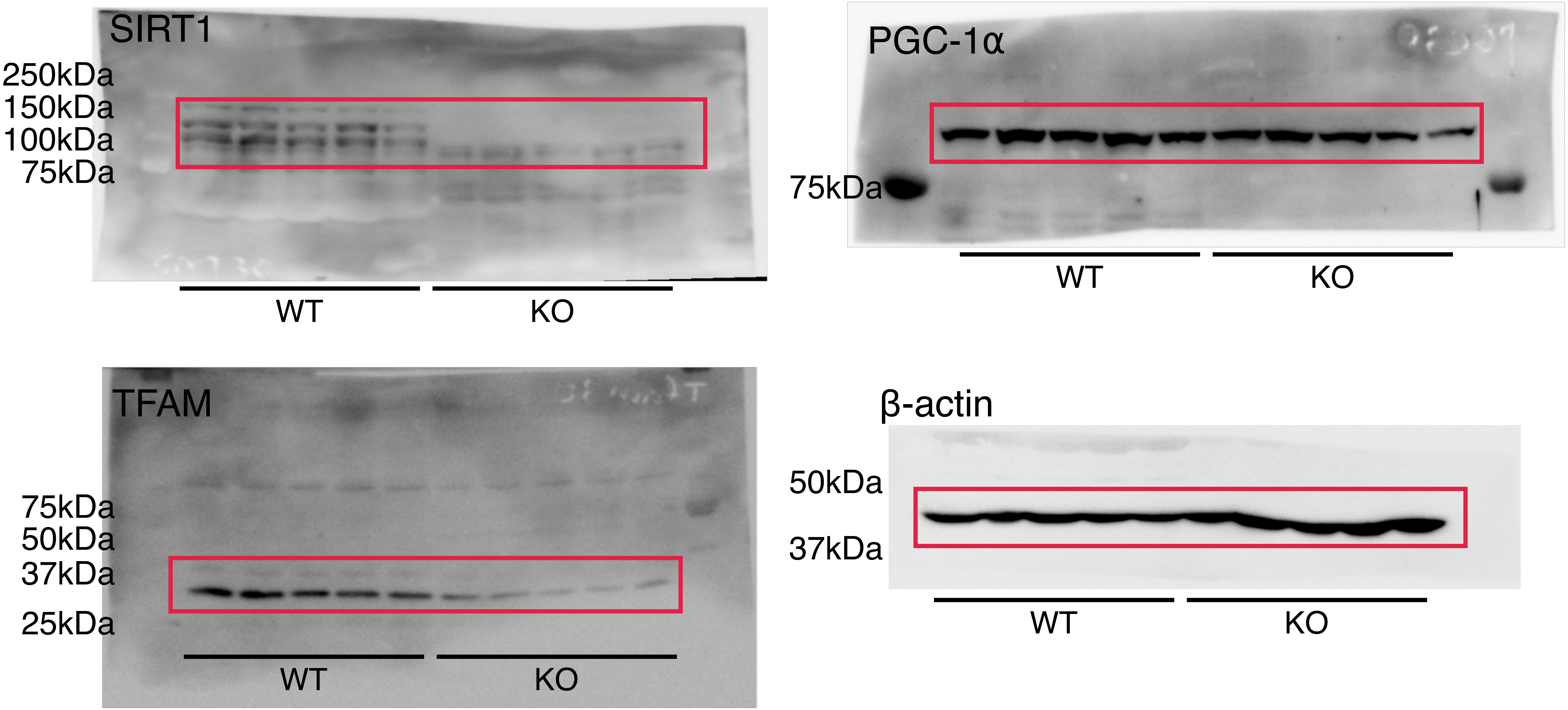


SIRT1
250kDa
150kDa
100kDa
75kDa
WT
KO
PGC-1α
75kDa
WT
KO
TFAM
75kDa
50kDa
37kDa
25kDa
WT
KO
β-actin
50kDa
37kDa
WT
KO

### Figure 5E

ZBTB16

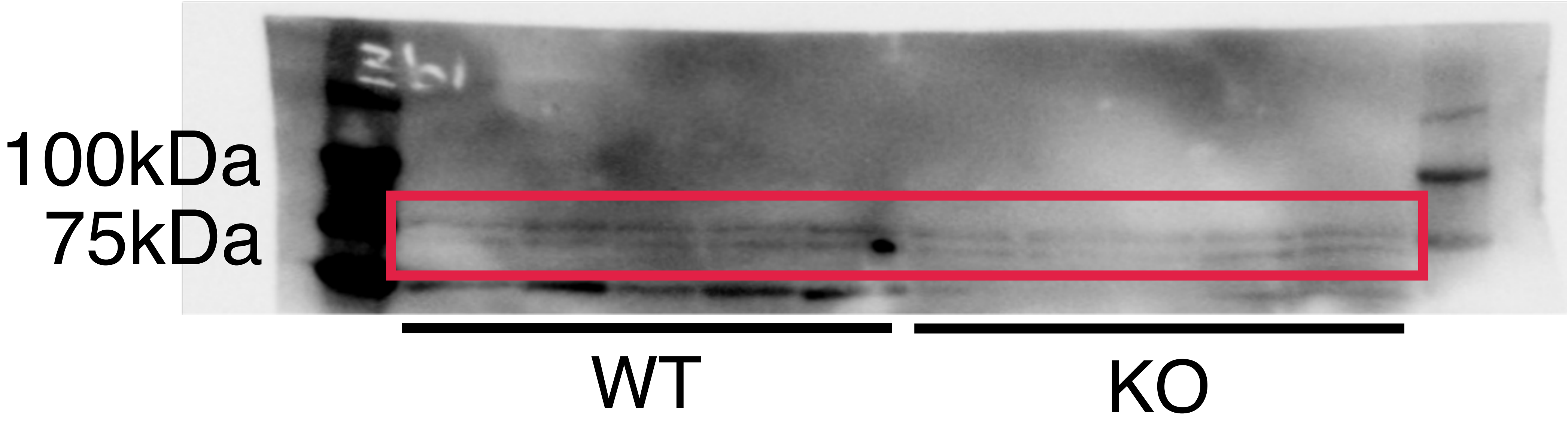


β-actin

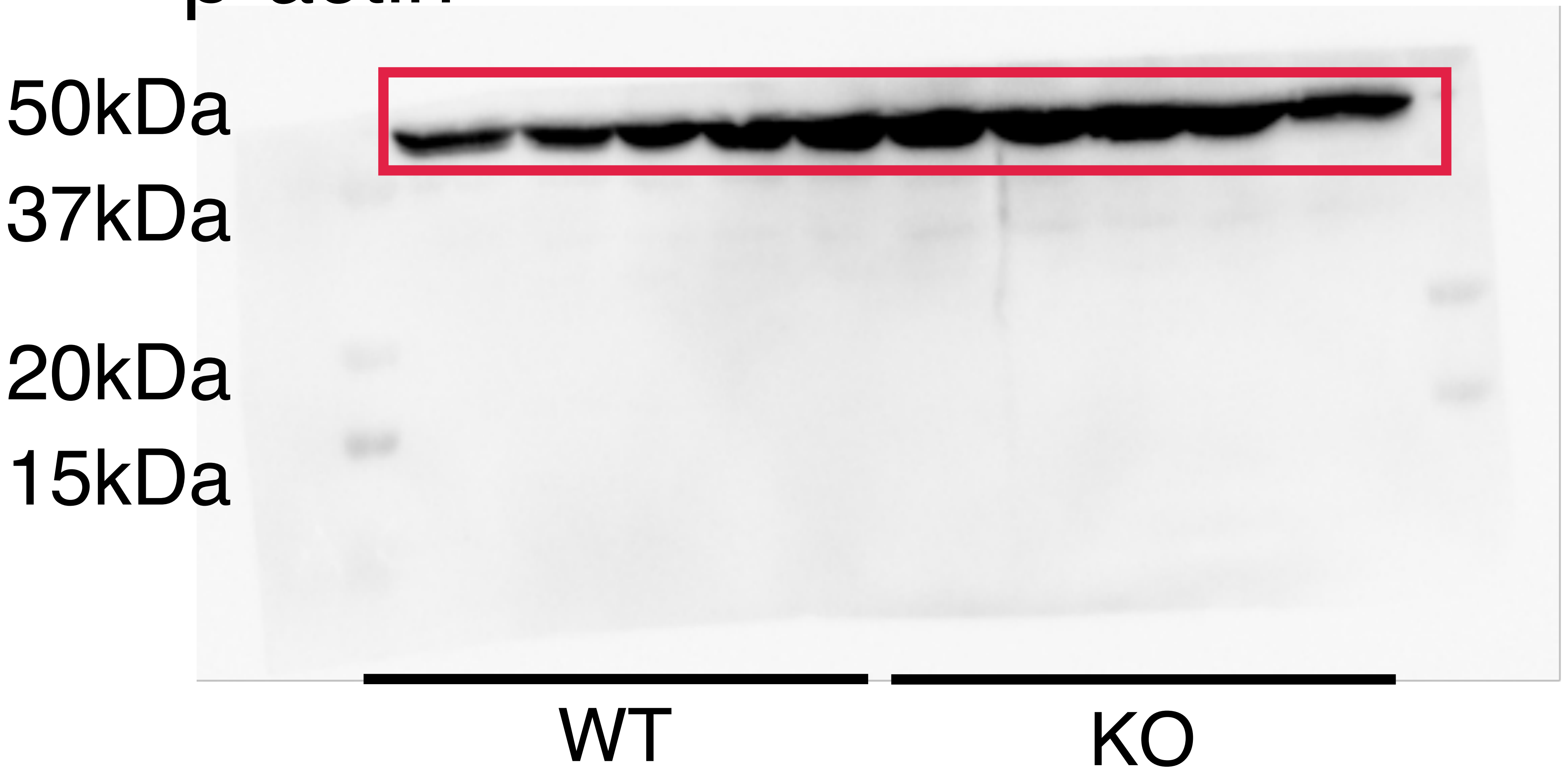


SERPINA3K

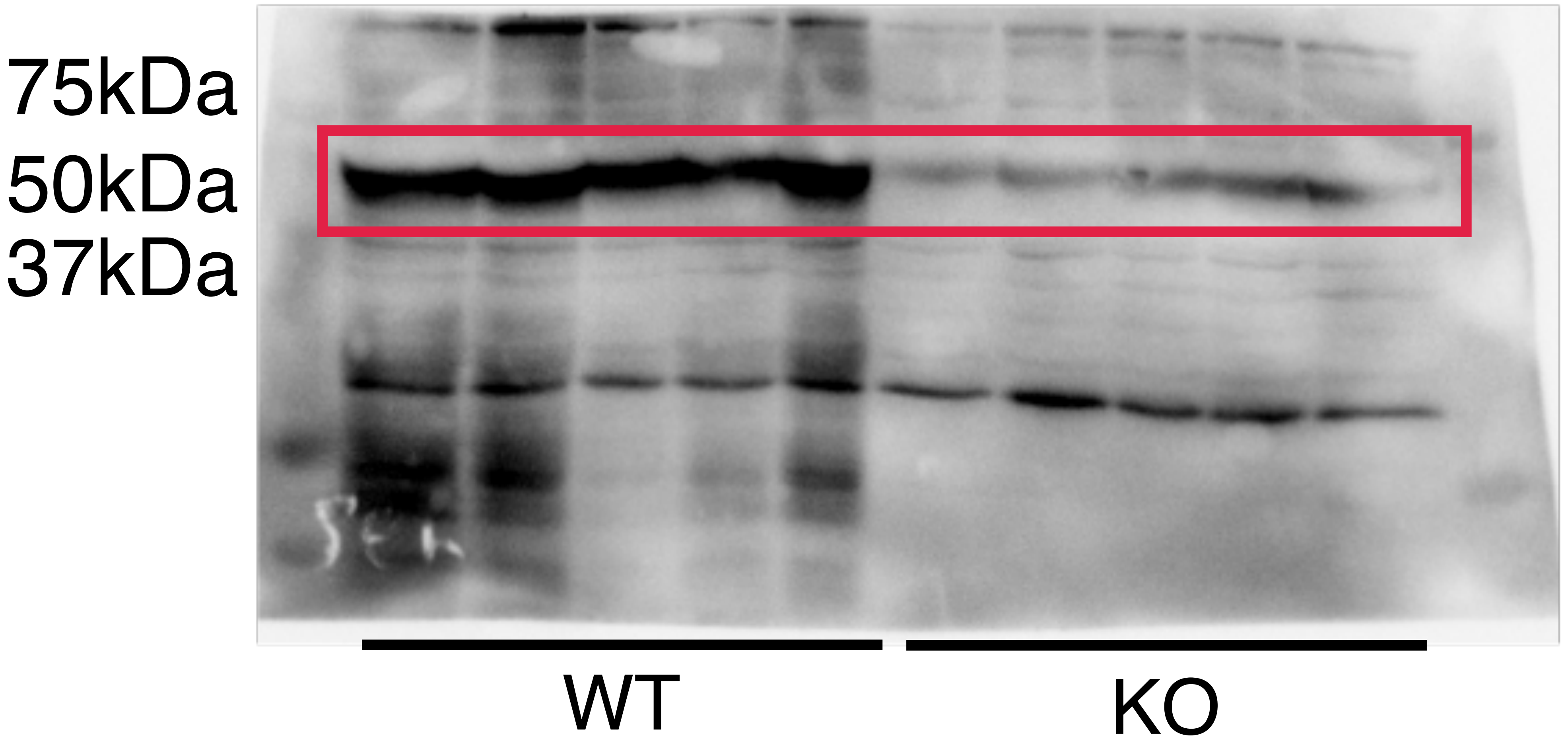


ApoM

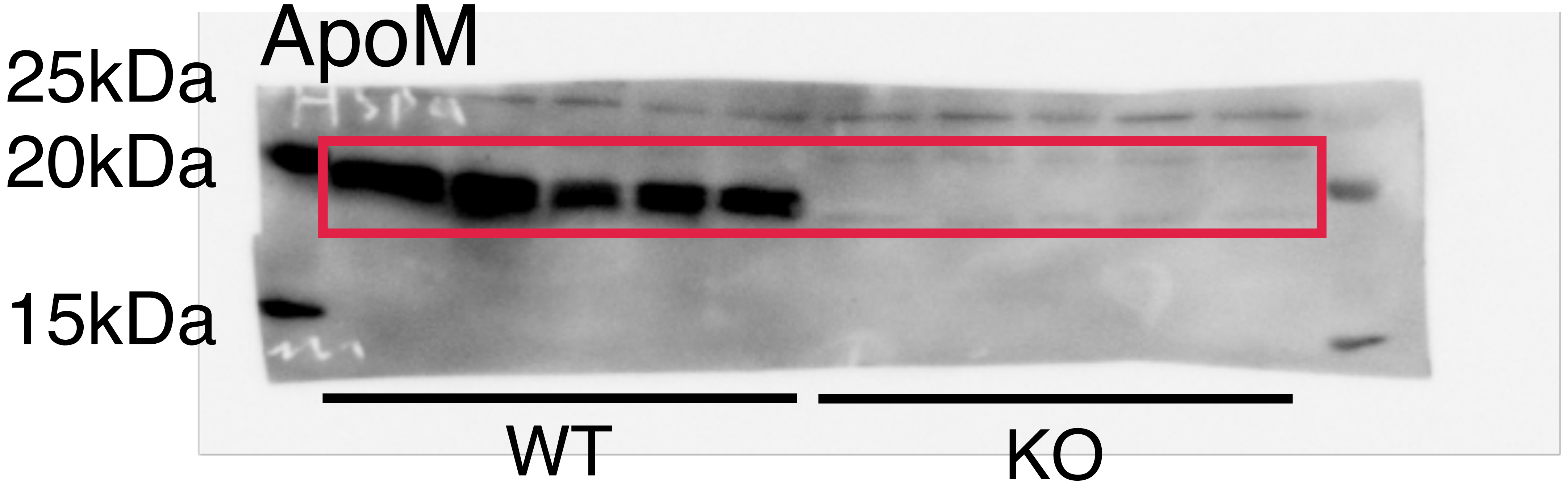

### Figure 5G

ZBTB16

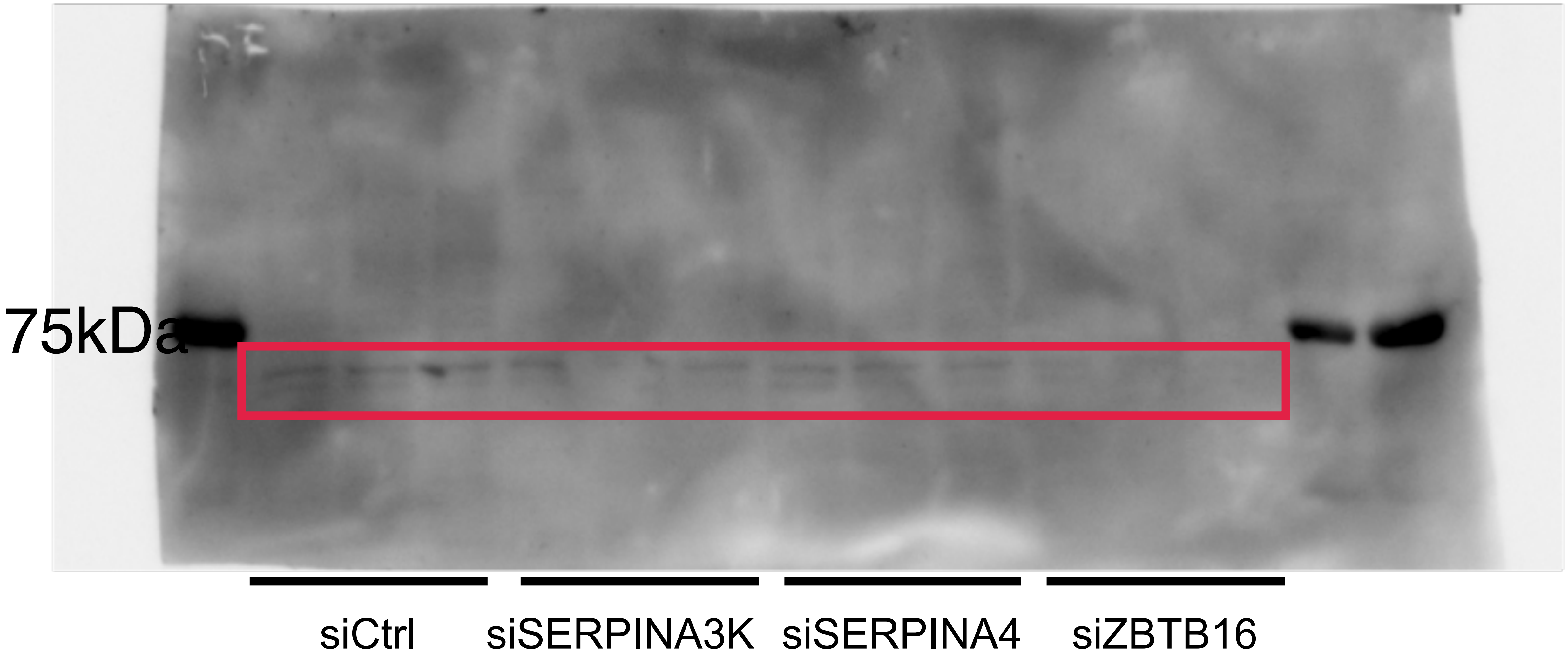


SERPINA3K

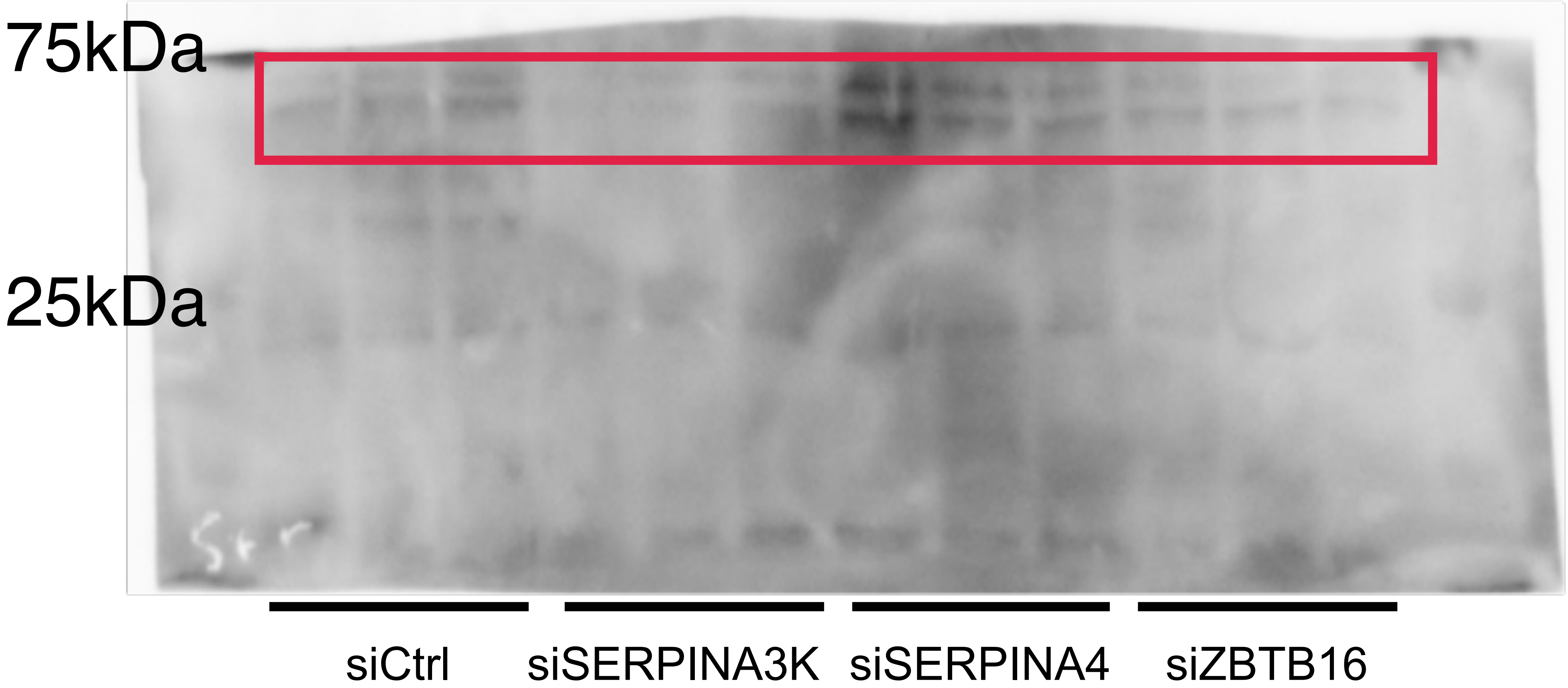


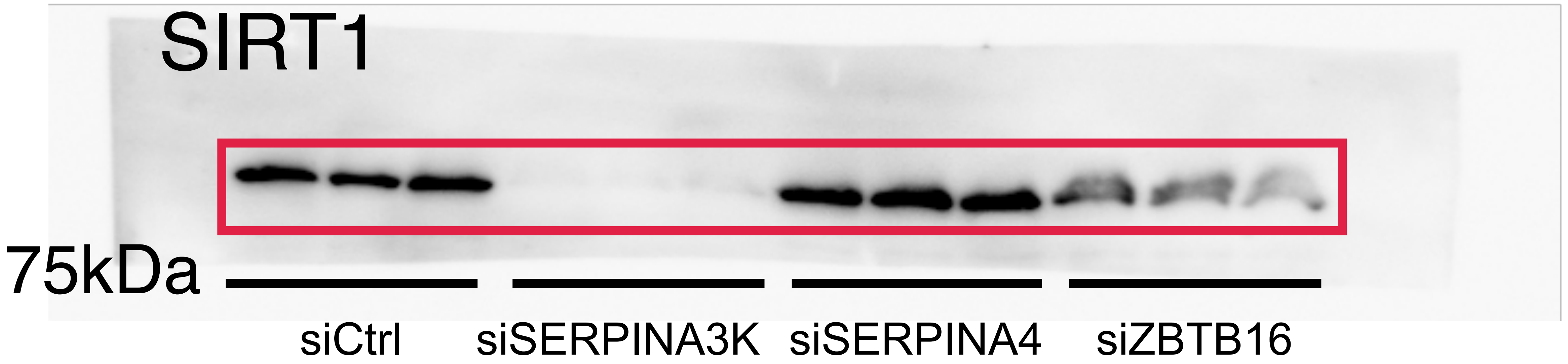


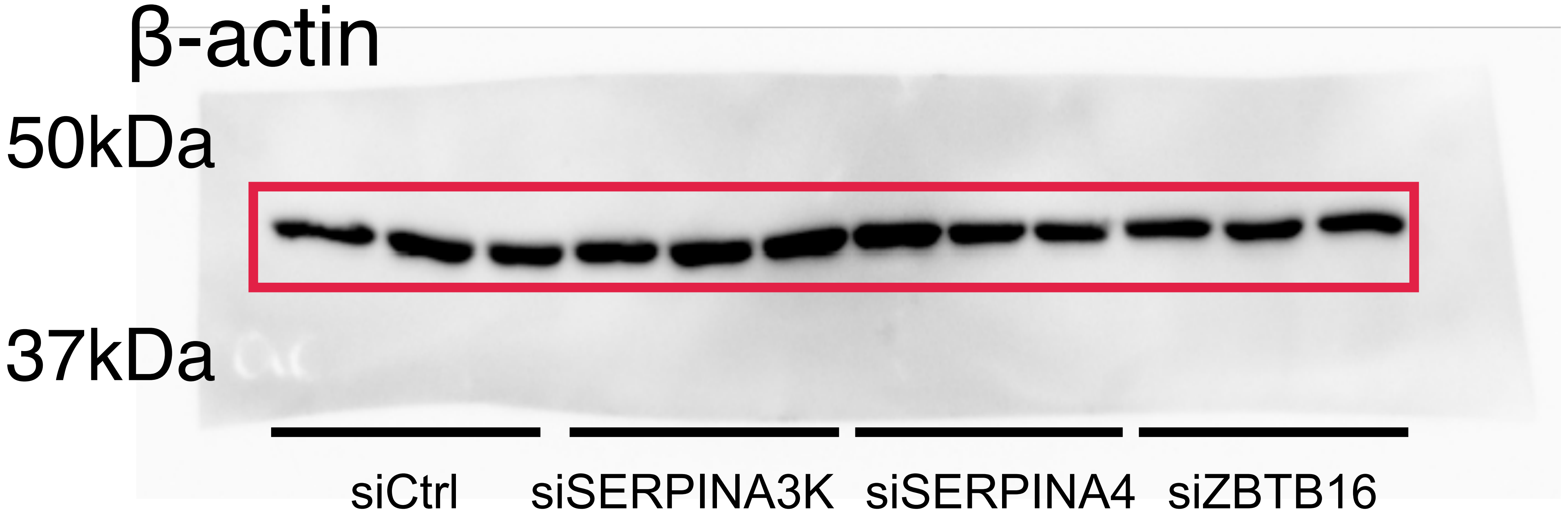

### Figure 5G

Caspase-3

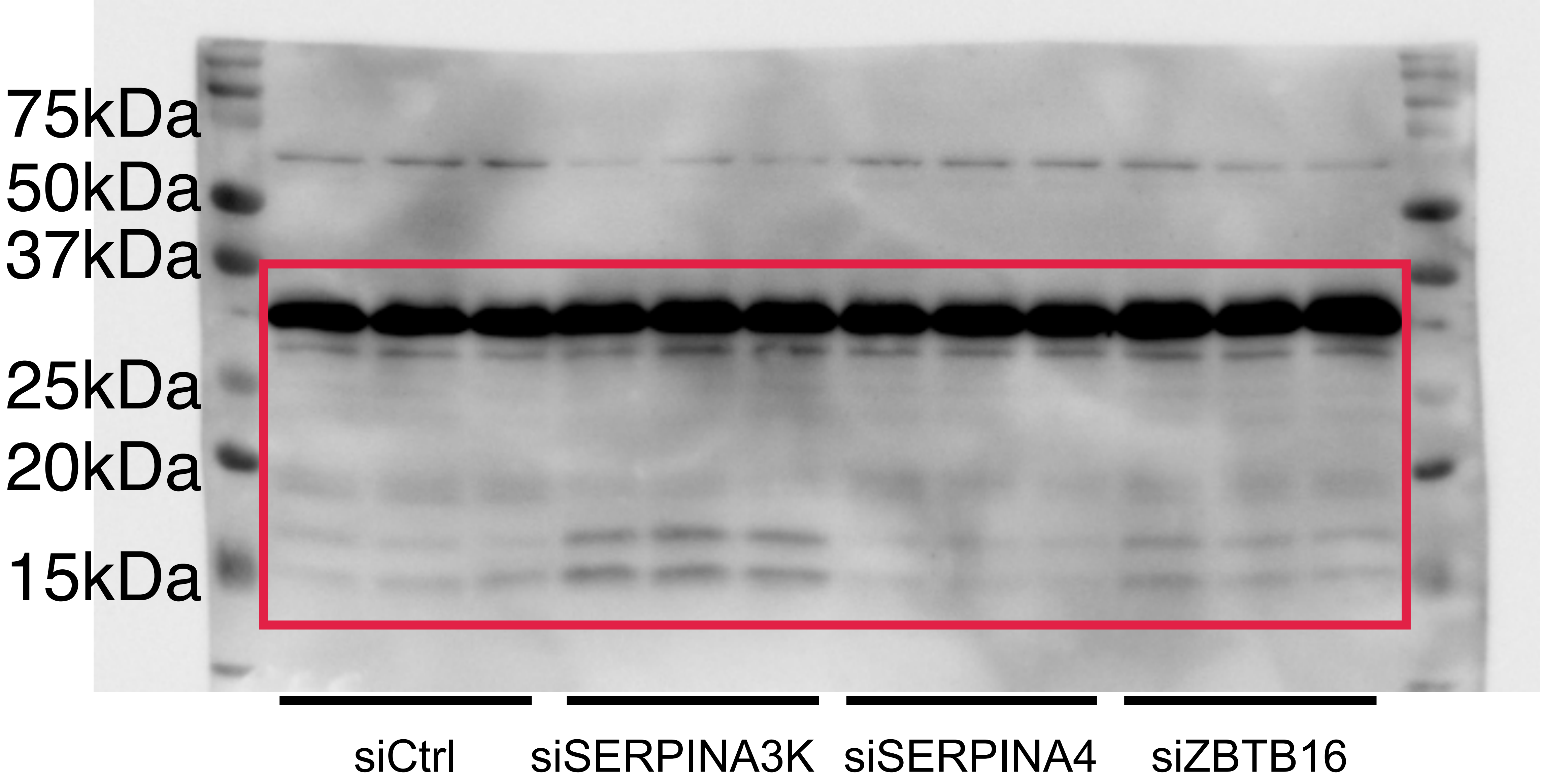


BAX

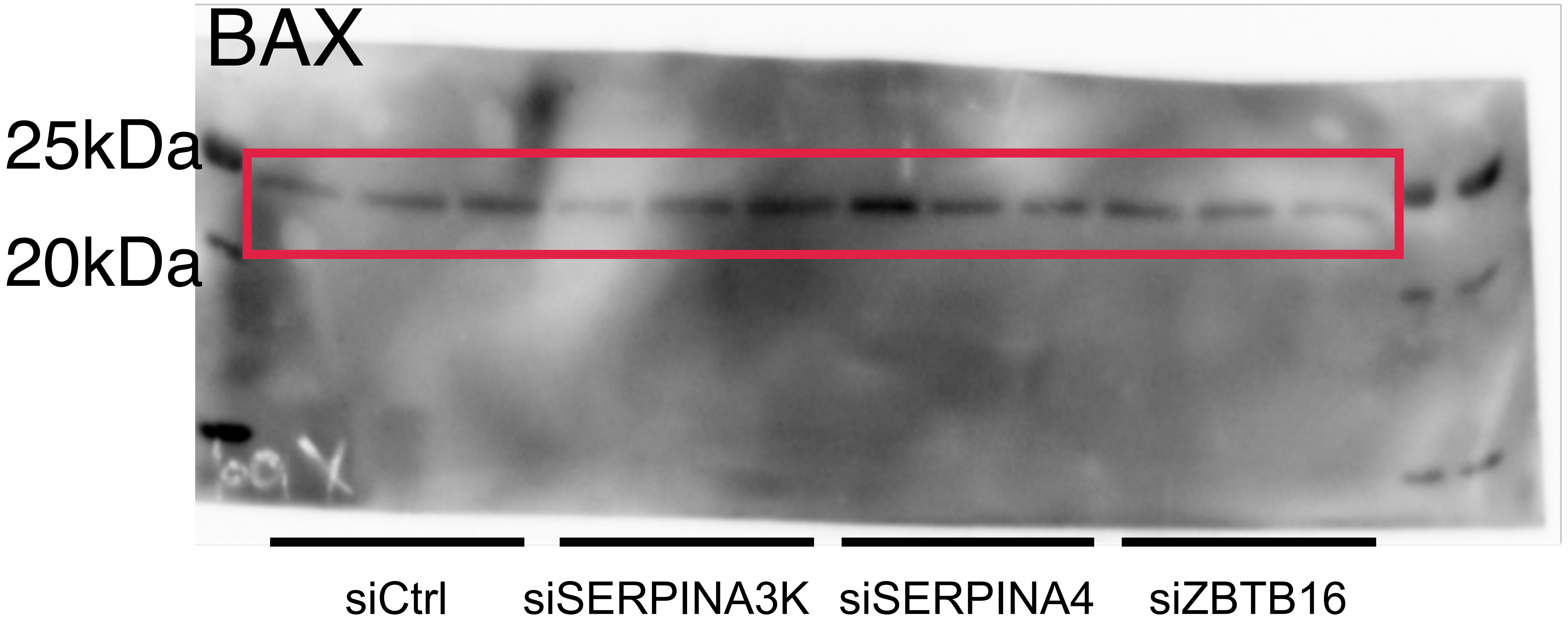


BCL-2

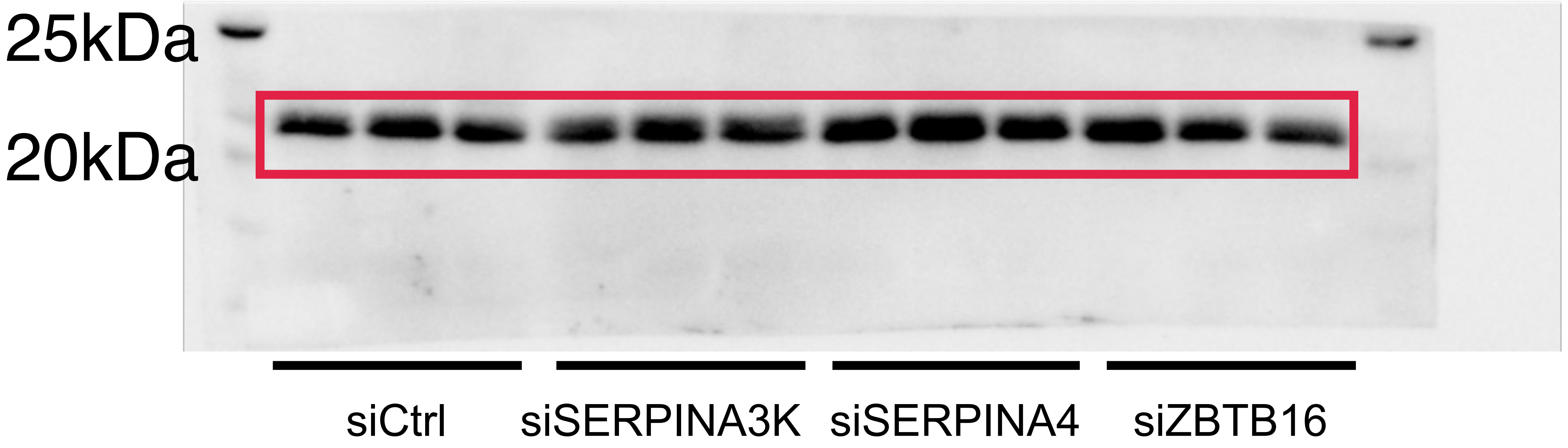

### Figure 6B

Total Protein (Revert 700)

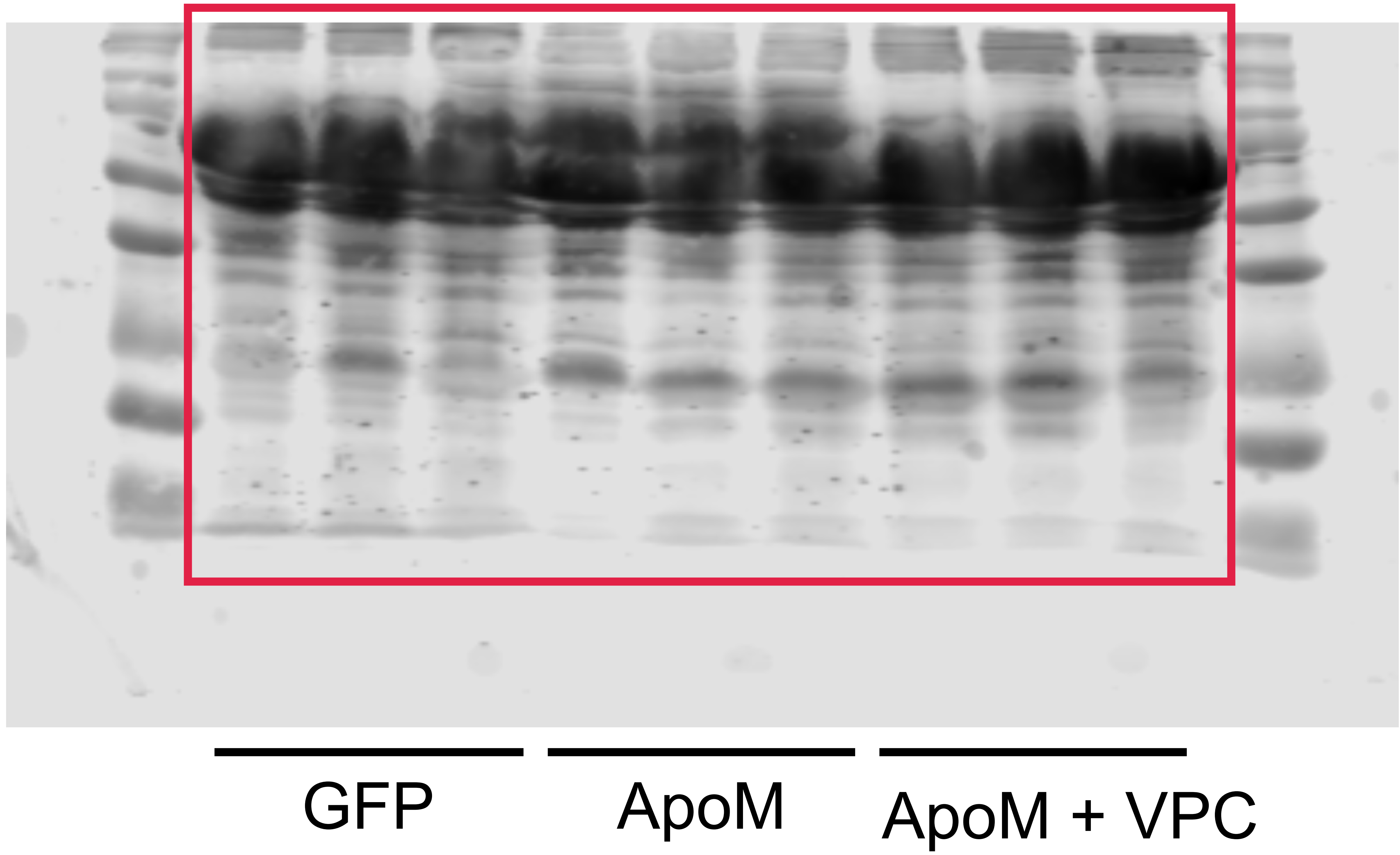



ApoM

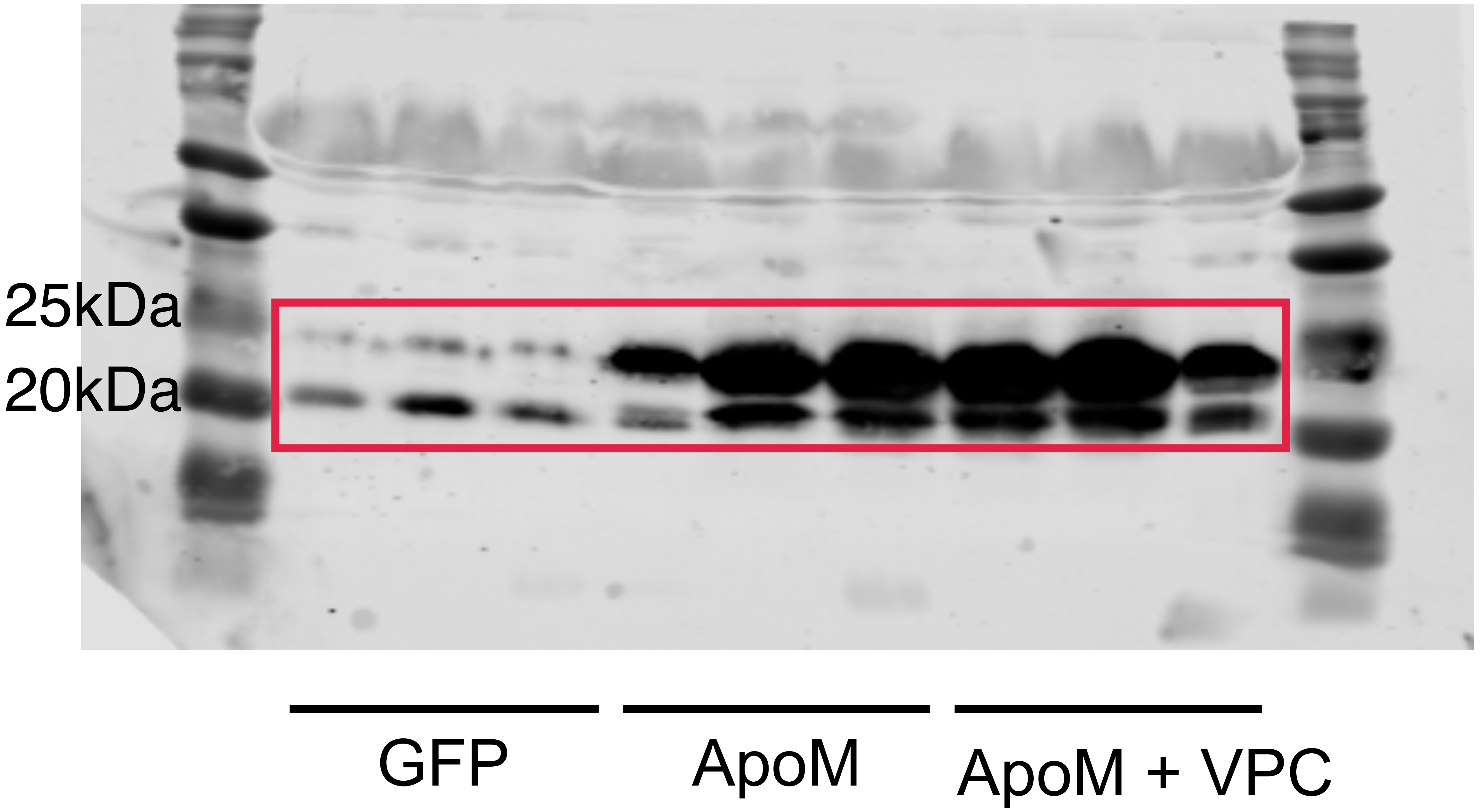

### Supplementary Figure 1A

pAKT

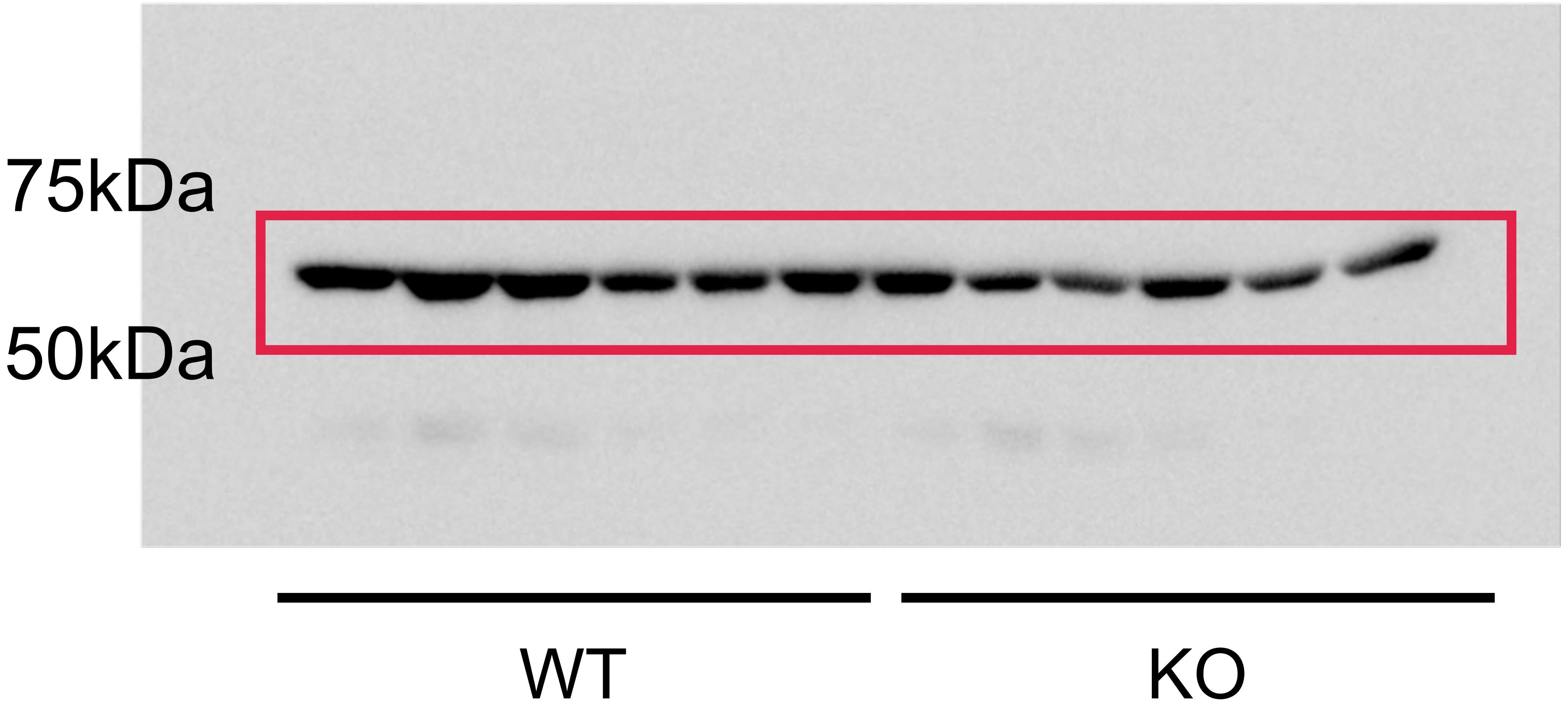


tAKT

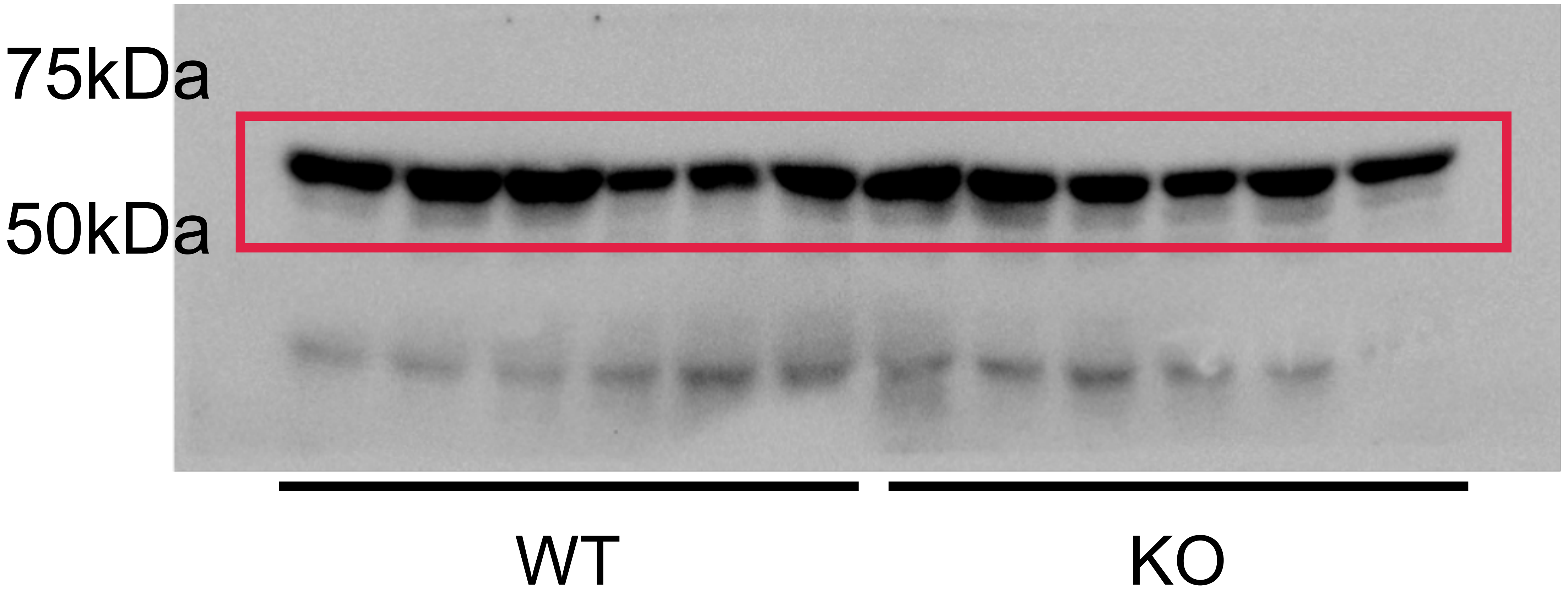

### Supplementary Figure 1C

Caspase-3

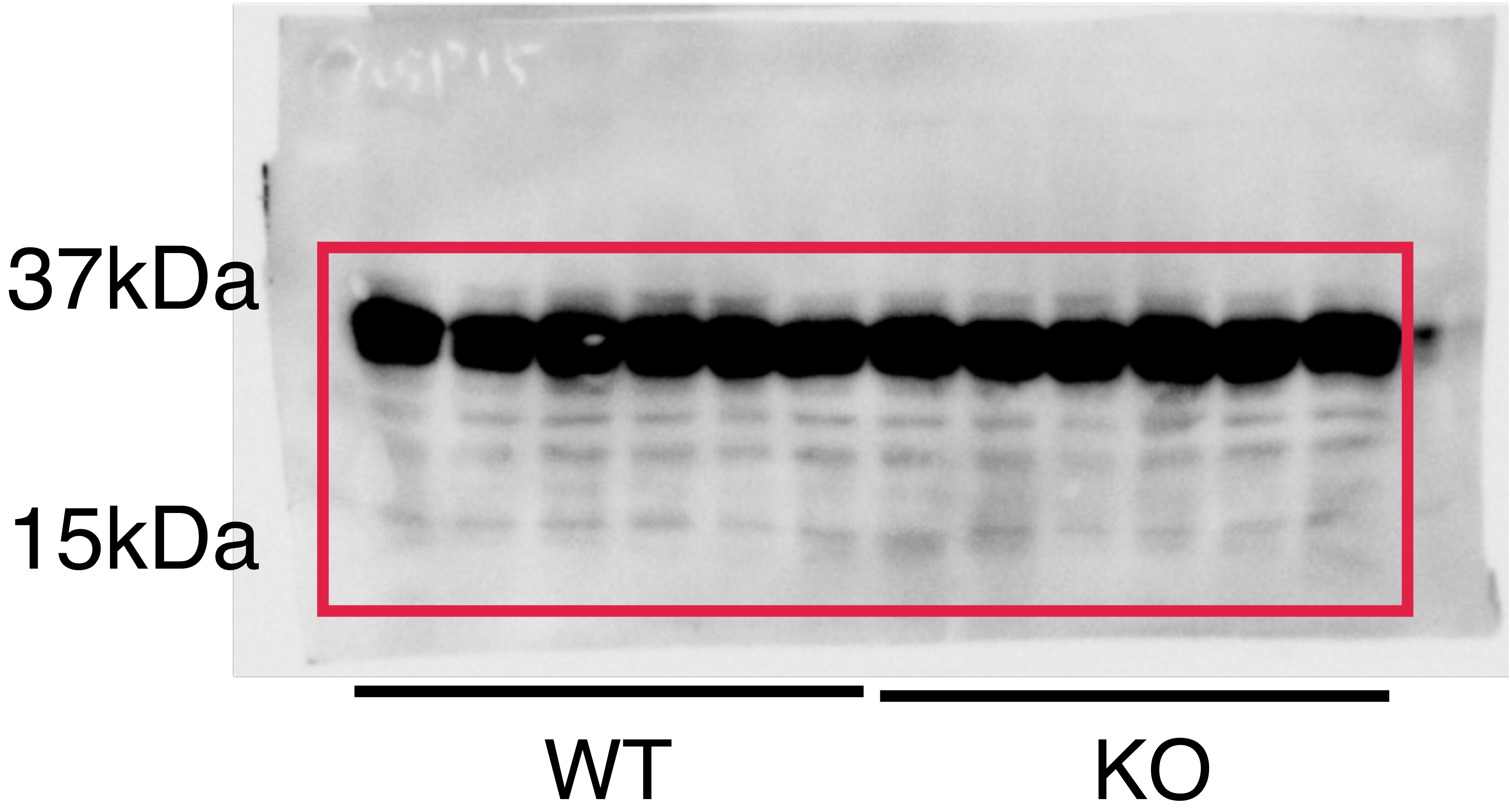


BCL-xL

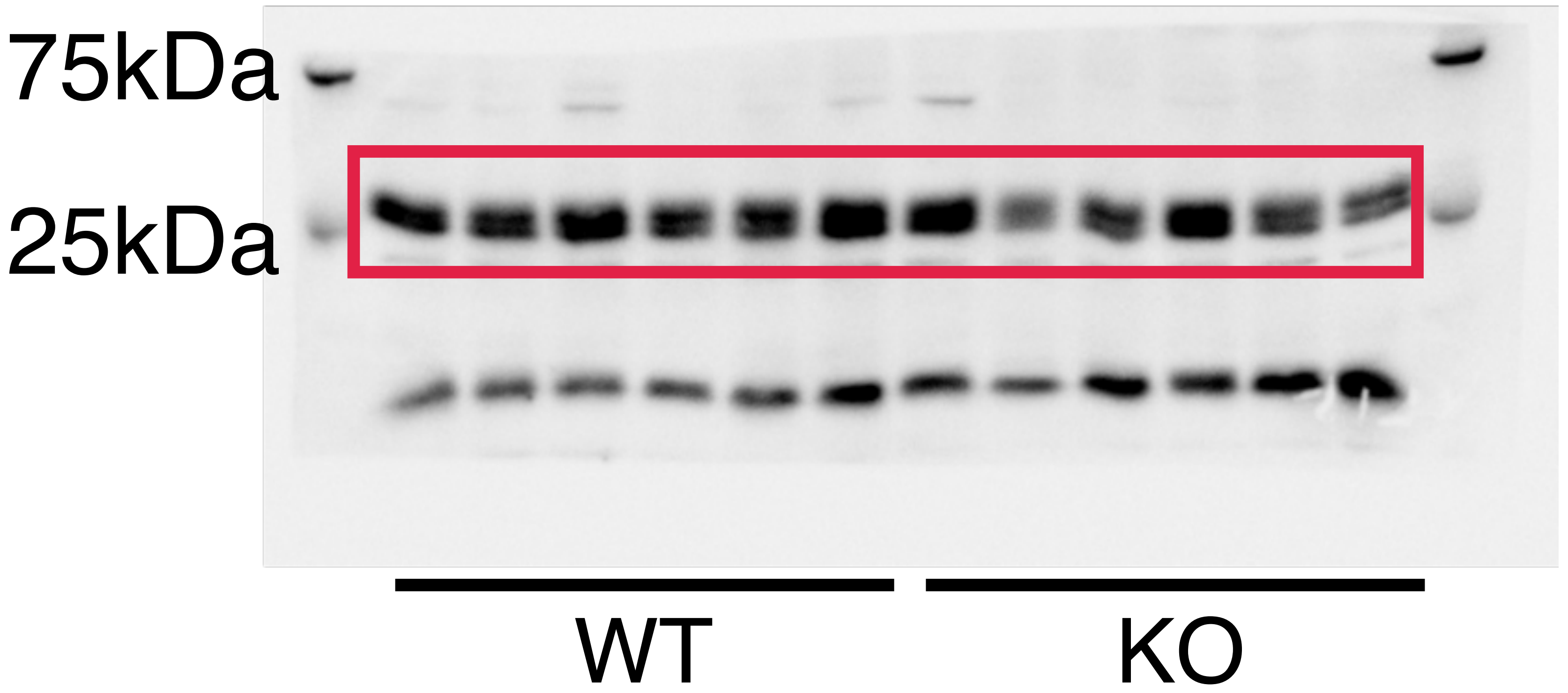


BCL-2

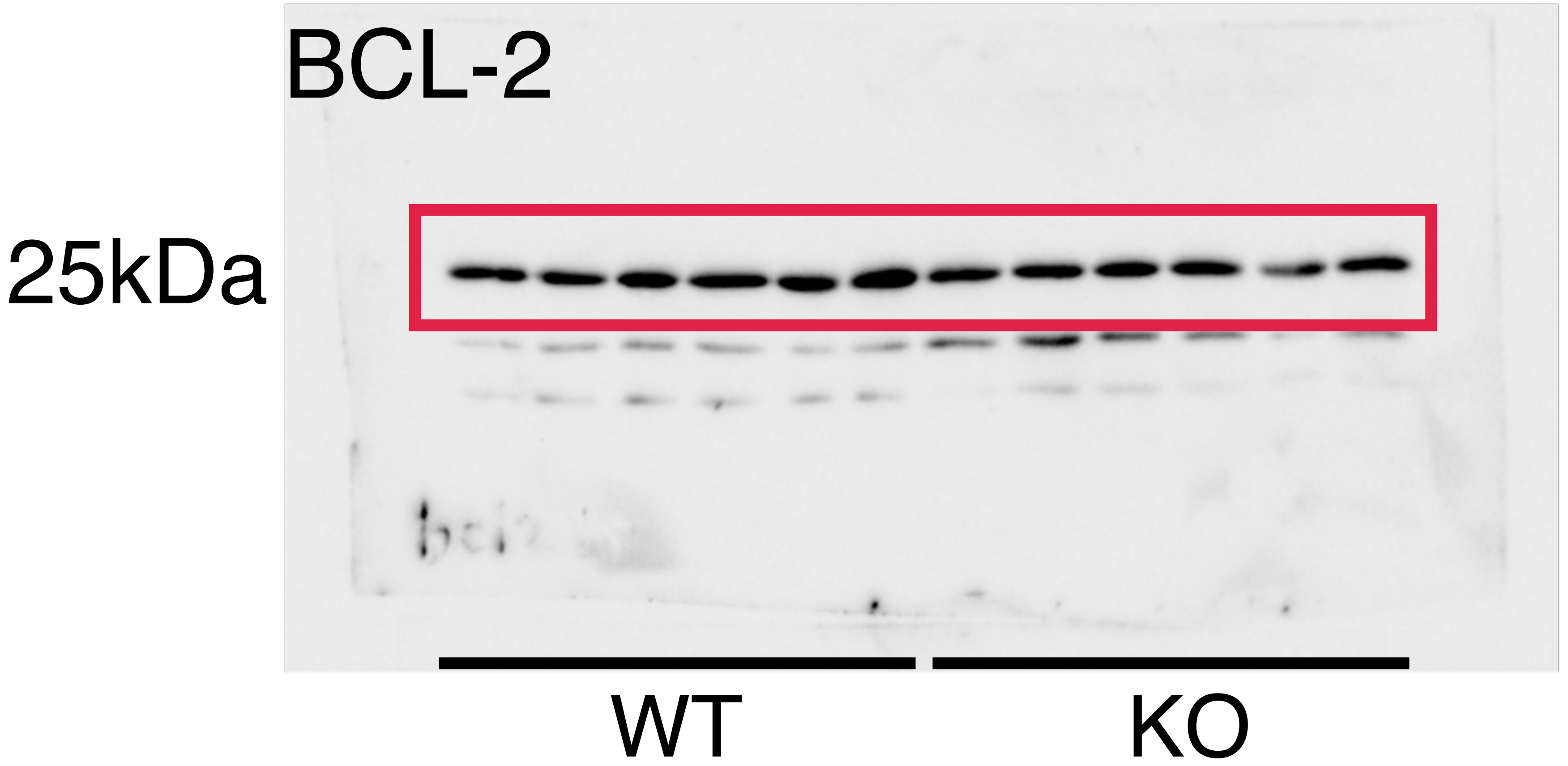


BAX

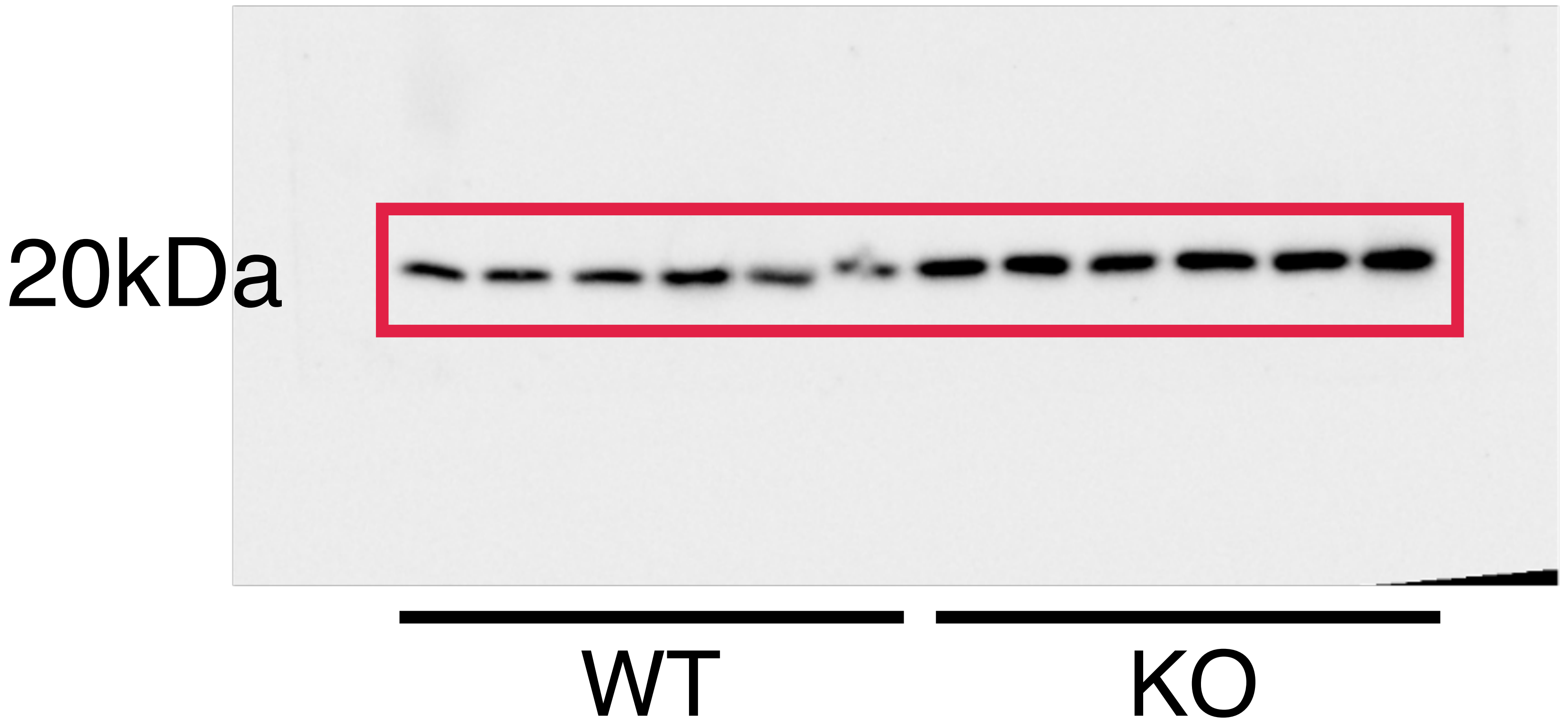

### Supplementary Figure 1E

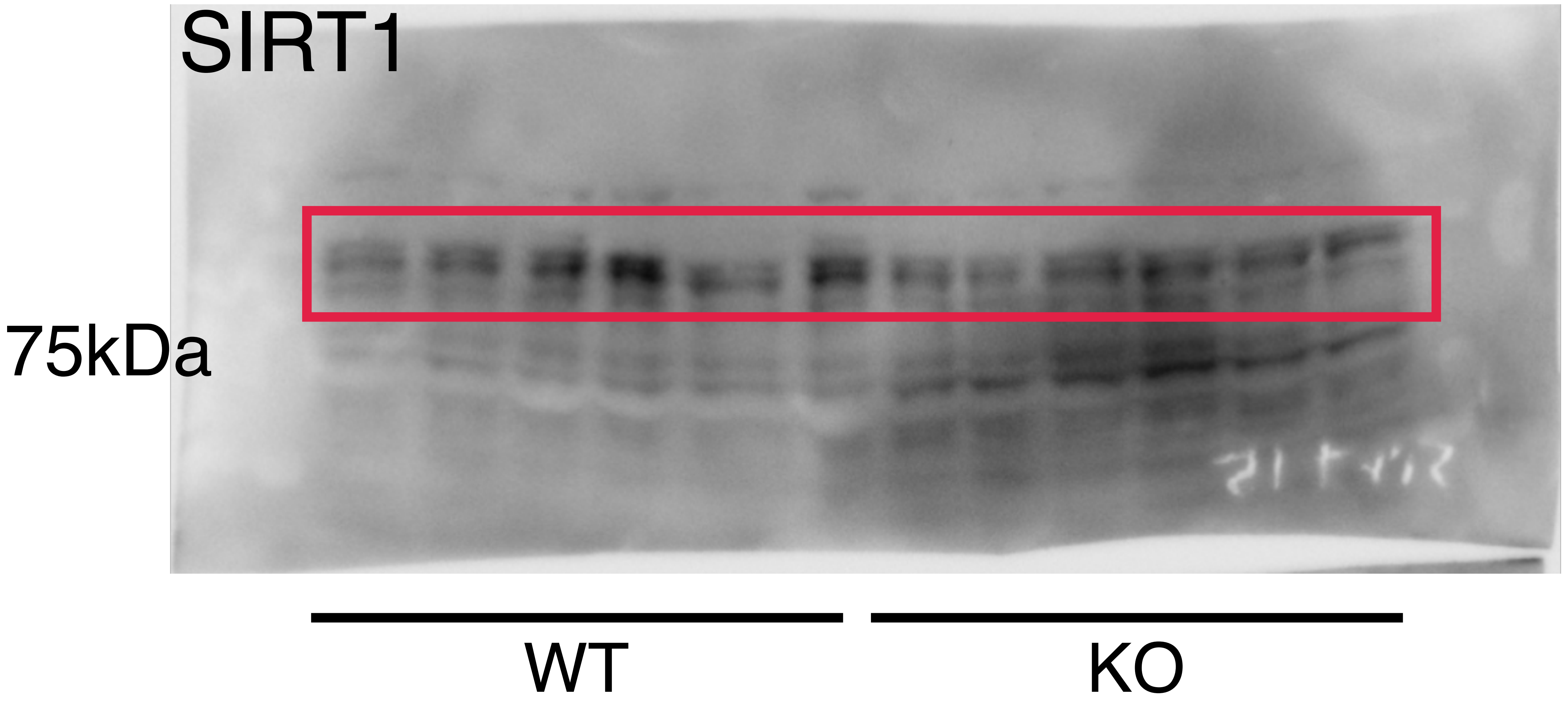


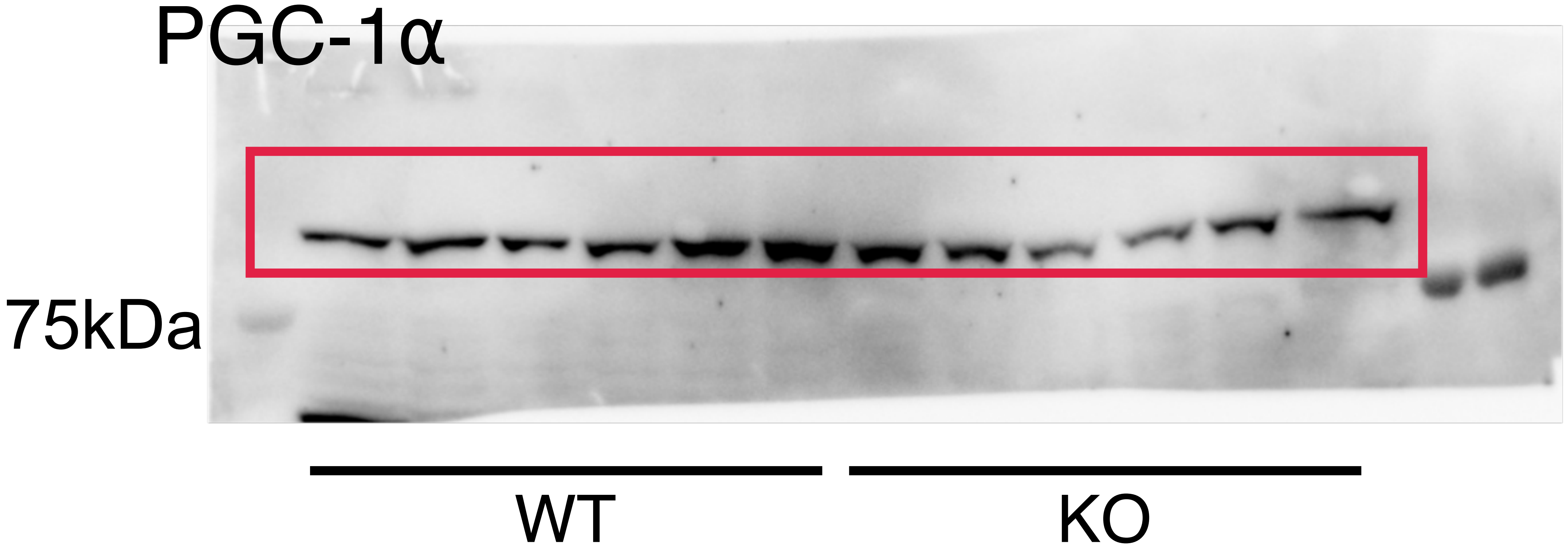


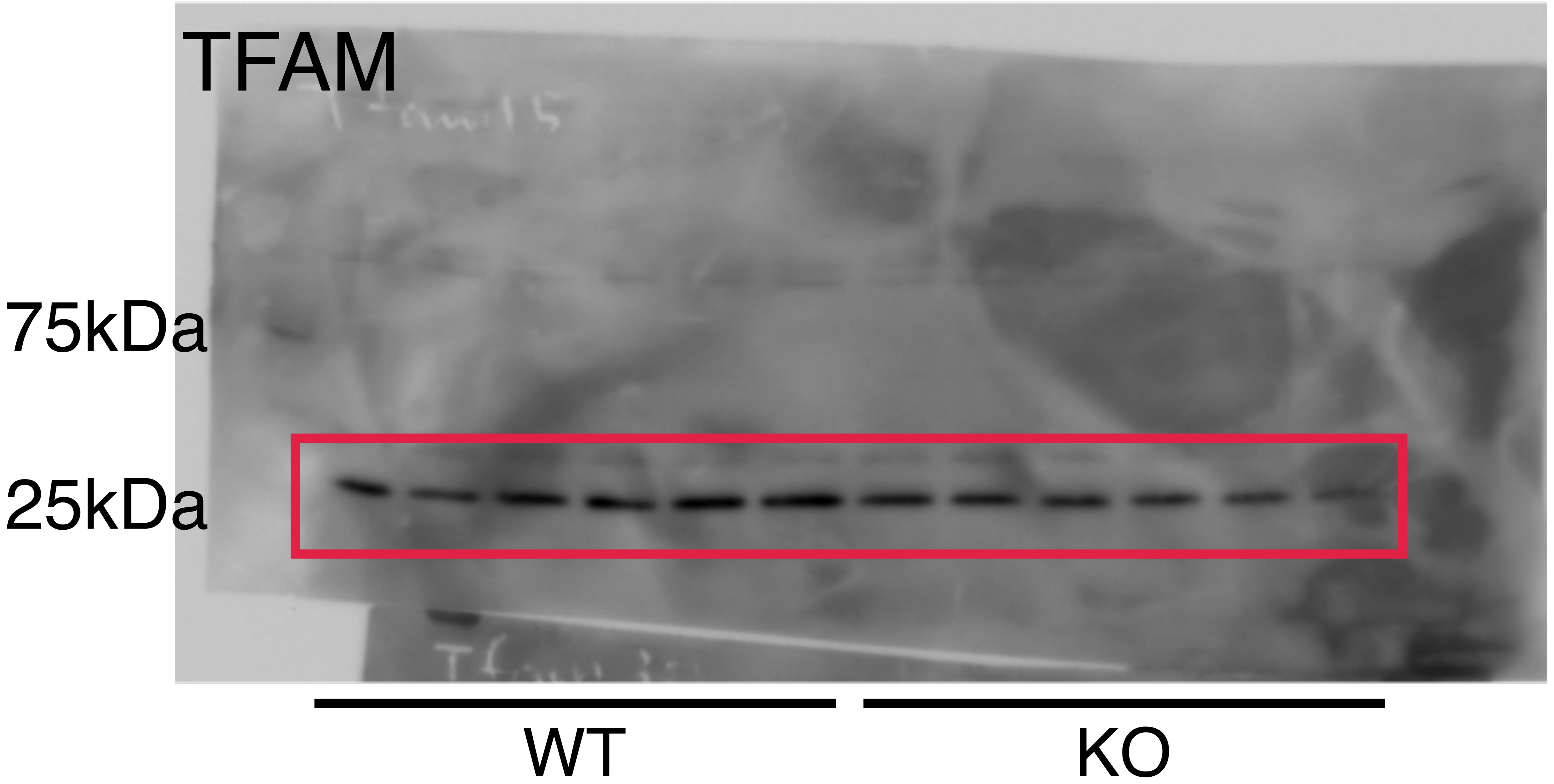


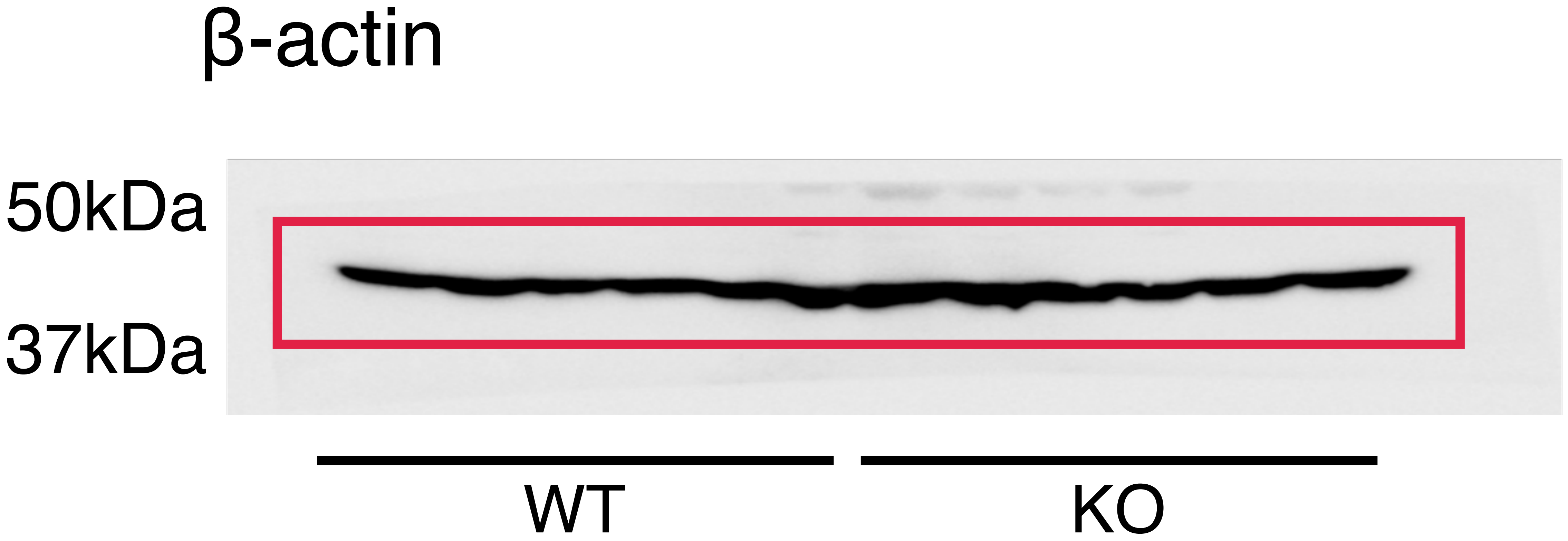

### Supplementary Figure 3A

ZBTB16

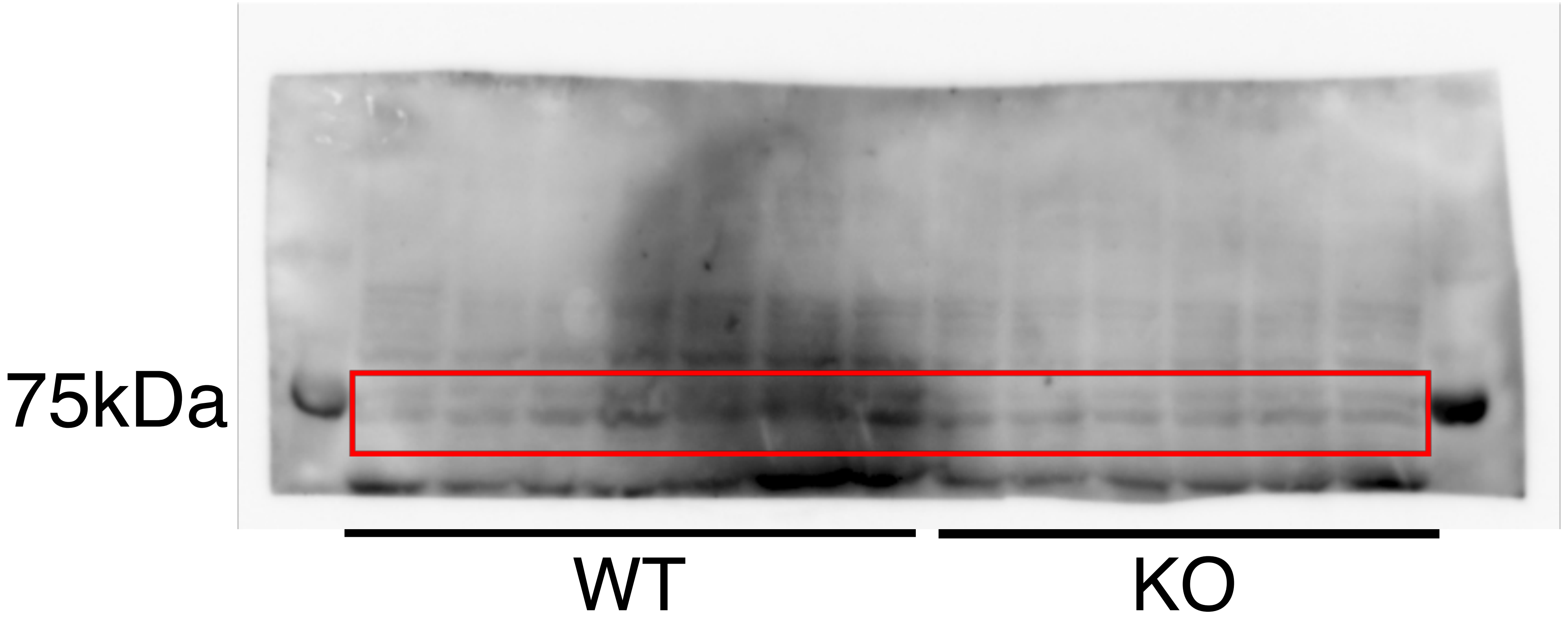


β-actin

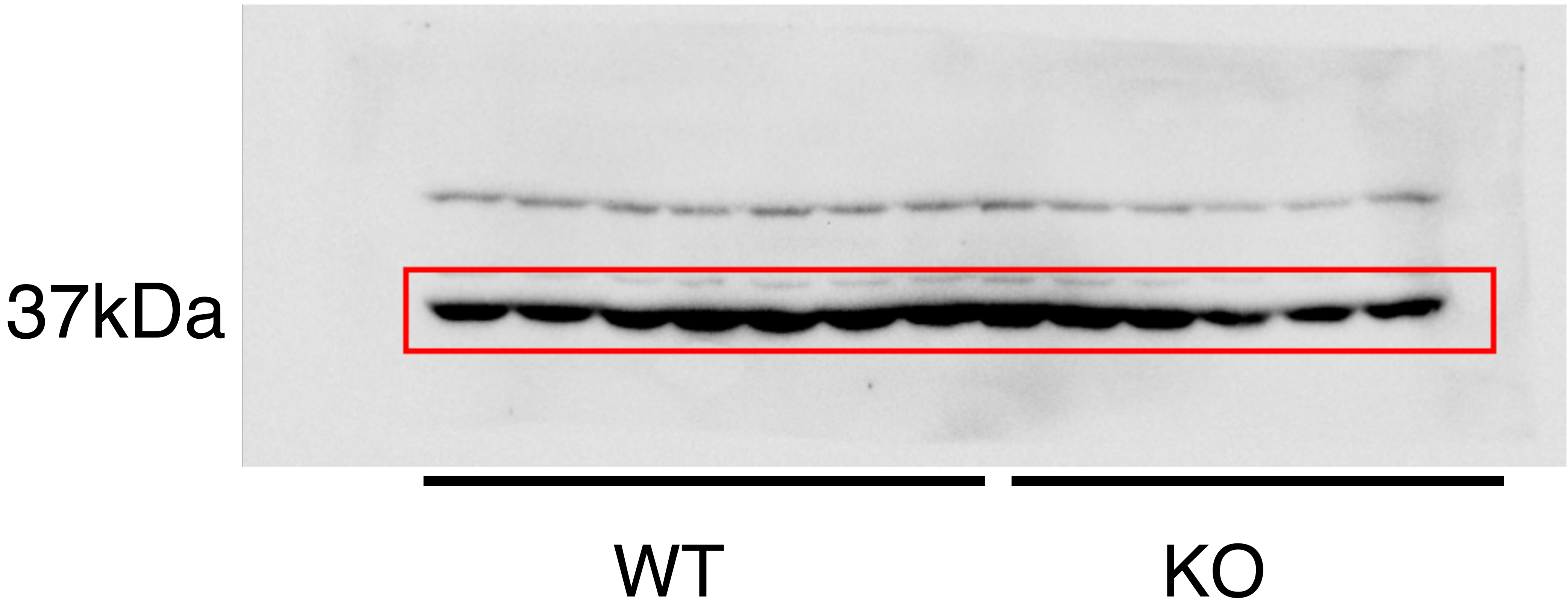

### Supplementary Figure 3C

ZBTB16

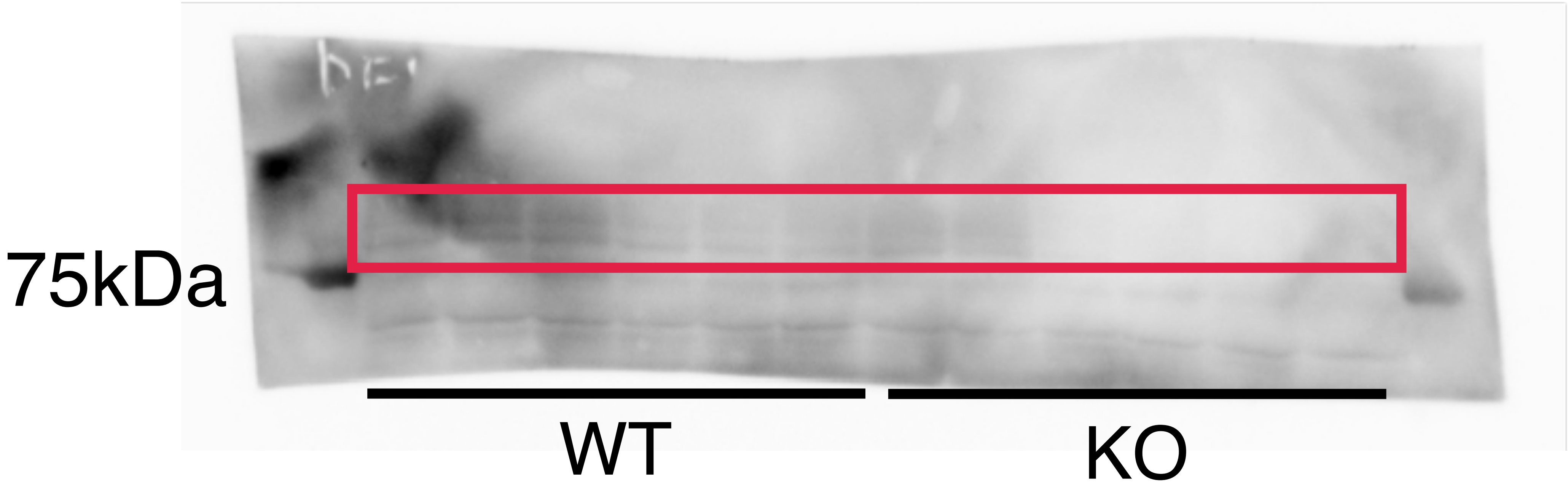


β-actin

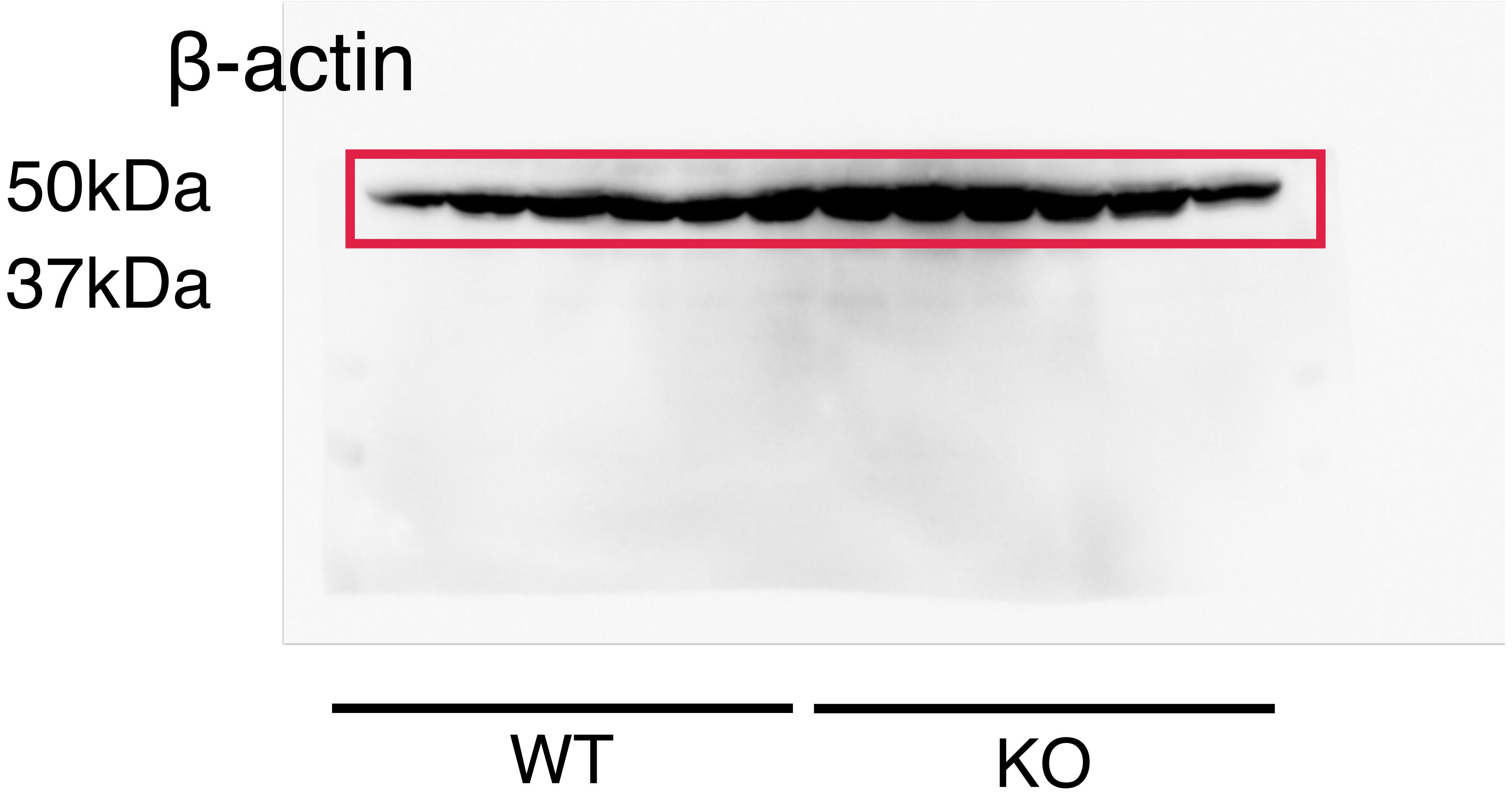


SERPINA3K

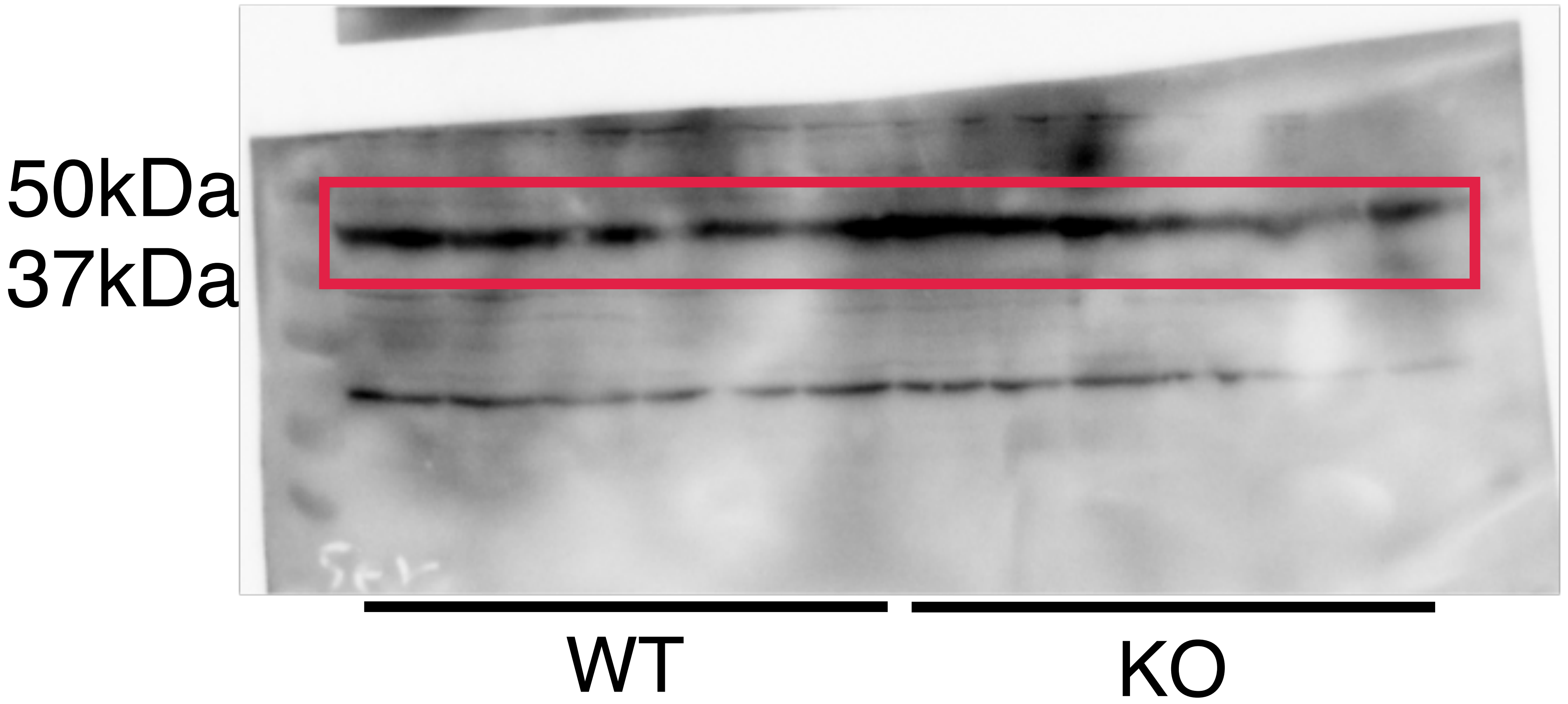


ApoM

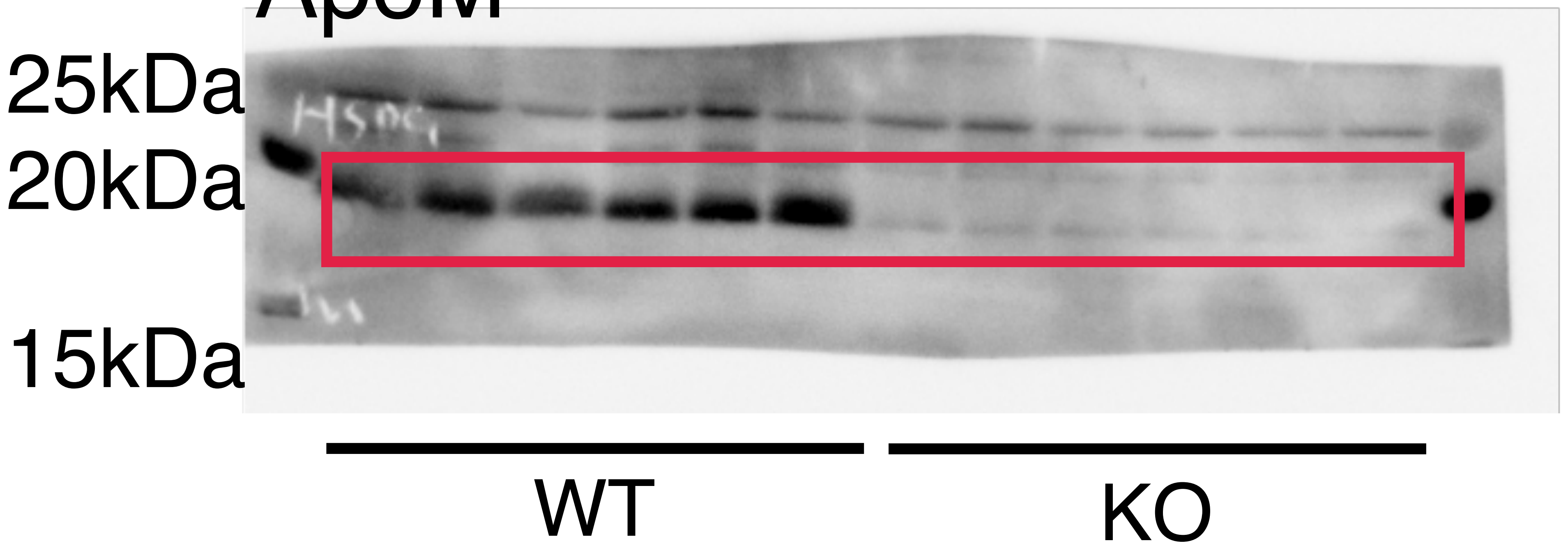
